# ITS2 ribotyping and bioprospecting of fungal endophytes from horticultural plants (*Lantana camara, Mangifera indica* and *Manilkara zapota*)

**DOI:** 10.64898/2026.12.22.775572

**Authors:** Enthai Ganeshan Jagan, Natesan Sundaresan, Malathi Selvaraj, Pandy Rajapriya, Mohan Pandi

## Abstract

Plants have coevolved with microorganisms and host a variety of them to confer physiological and fitness benefits. Documenting the diversity of the microorganisms is vital to understand the plant-microbe interactions and also to scout for novel biomolecules from plant and microbial sources as a part of bioprospecting programs. Hence, we report an exploration of endophytic fungi from leaves of three horticultural plants (*Lantana camara*, *Mangifera indica*, *Manilkara zapota*). A total of 98 isolates were obtained, of which 33 morphotypes were shortlisted through the removal of isolates with redundant culture characteristics. Thirty-three morphotypes were identified through Internal Transcribed Spacer (ITS) sequence and ITS2 ribotyping-based phylogenetic analyses. They were ascertained to be members of Ascomycota, representing 12 genera and 17 species. They were further cultured in M1D broth and culture filtrates were screened for bioactive potentials. Dicholoromethane (DCM) extracts of the endophytic fungal (*C. gloeosporioides* EGJMP3, *C. karstii* EGJMP15 and *P. hymenocallidicola* EGMP42) culture filtrates exhibited good antibacterial potential against *Escherichia coli*, *Klebsiella aerogenes*, *Salmonella typhi* A, *Streptococcus pneumoniae* and *Staphylococcus aureus* and their minimal inhibitory concentration were recorded. Their total phenolics, flavonoids and antioxidant potentials were also documented. Also, they effectively controlled the proliferation of PC3 cells *in-vitro* at IC_50_ value of 414.36 ± 8.67 μg/mL, 70.33 ± 5.24 μg/mL and 129.18 ± 3.92 μg/mL respectively. An increase of the cell population in the S stage of the cell cycle and Sub-G0 stages signaled the cell cycle arrest and cell death upon treatments. GC-MS analyses of the DCM extracts of culture (*C. gloeosporioides* EGJMP3, *C. karstii* EGJMP15 and *P. hymenocallidicola* EGMP42) filtrates proved the presence of quinones, anthracenes, fatty acids, glycosides esters which could be attributed to the observed activity. Further characterization of the bioactive metabolites from these fungal isolates, could result in potential therapeutic molecules.

## 1. Introduction

Therapeutic biomolecules from natural sources are most extensively investigated in new drug discovery and development programs (Salvador-Reyes and Luesch, 2015; Uzma *et al*., 2018). Among the diverse biological entities in nature, endophytic fungi represents a rich source of secondary metabolites and the vastness of the literatures available in public domain stands a testimony of them to be a treasure trove of bioactive metabolites. Endophytic fungi, are an enormously diverse group, habituating the living internal tissues of plants without causing any immediate overt negative effects. Considerable emphasis on tapping its pharmaceutical potentials has been surging (Strobel and Daisy 2003; Suryanarayanan *et al*., 2009; Gupta and Shukla 2020). The highly diverse molecular scaffolds (terpenoids, polyketides, phenylpropanoids, alkaloids, glycopeptides, etc.,) of such bioactive metabolites with interesting biological activities holds greater promises (Brase *et al.,* 2009; De Souza *e al.,* 2011; Davidson and Brimble, 2019). New structural and functional novelties of these bioactive compounds and their potentials, have heightened the research interests of academics and pharma industries globally (Yu *et al.,* 2010; Deshmukh *et al.,* 2018; Ancheeva *et al.,* 2020; Gupta and Shukla, 2020).

Endophytic fungi exhibiting mutualistic interactions with host, have been documented to produce or aid in production of host metabolites (Nicoletti and Fiorentino, 2015; Garyali *et al.,* 2019; Satheesan and Sabu, 2020). Furthermore, host-fungal interaction has been reported to result in new metabolites production *in plantae* and *in vitro* (Qin *et al.,* 2018). Also, as a consequence of the dynamic interactions with other co-inhabitants of varied trophic status, endophytic fungi produces bioactive metabolites predominantly to overcome the resource limitations owing to competition. Such antimicrobial metabolites garner greater significance with the emergence of pathogens (MRSA, VRE, MDRTB, ESKAPE, MDR-*Candida*, *Aspergillus* etc.,) resistant to the existing class of antimicrobials (Mulani *et al.,* 2019). Recently, more than 75 diverse metabolites with antimicrobial potentials have been reported from endophytic fungi, during a short period of 2016-2020 (Newman and Cragg, 2020). Anticancer metabolites have been the other major target in most bioprospecting investigations. Despite the advancements in cancer therapies, the need for access to affordable chemotherapy has been central to managing the rapidly increasing global burden of cancer. More than 100 potent anticancer metabolites have been reported from endophytic fungal sources and several of it, through a slew of synthetic and combinatorial approaches, has been in therapeutic use. Taxol, campothecin, vincristine and vinblastine are - widely used anticancer compounds extracted from fungal endophytes (Gupta & Shukla 2020).

As the emphasize for the concerted efforts in bioprospecting endophytic fungi (Strobel and Daisy 2003; Suryanarayanan *et al.,* 2009), mining their genomic and proteomic characteristics, to gain an insight of the biosynthetic pathways of bioactive metabolites for their industrial production has been steadfast (Qiao *et al.,* 2020; Wei *et al.,* 2021), an equally pertinent issue of establishing the correct identity of the organism demands attention to ensure clarity throughout scientific community (Money 2013). Although, fungal identification and taxonomy has made big strides in moving past the subjective morphological based evidences by embracing the molecular phylogeny, and ‘one fungus, one name’ resolution, it’s still muddled with misidentified and taxonomically ambiguous groups (Schoch *et al.,* 2014). Internal transcribed spacer (ITS) based molecular identification had been in practice for about more than two decades and it’s been endorsed as a reliable marker by the Consortium for the Barcode of Life (CBOL) and the Fungal Barcoding Consortium (Schoch *et al.,* 2012). ITS has been documented to provide phylogenetic resolutions at genus level and its continued use over other markers (tub, act, cox, gapdh, chs-1) accounts for one of the largest compendium of fungal data available in public databases (Nilsson *et al.,* 2019).

Currently, ITS2 a rapidly evolving sub-region of ITS marker has been in limelight for its widespread usage in fungal identification (Yu *et al.,* 2017; Yang *et al.,* 2018). It inherits the phylogenetic utility of ITS marker and in addition, its secondary structural features possess conserved patterns, compensatory base changes (CBCs) and other hot spots of evolution (hemi-CBCs resulting from insertion/deletion and transition/ transversion), which are of greater prominence in species delimitation (Reblova and Reblova 2013; Wolf *et al.,* 2013). ITS2 sequence – structure guided phylogenetic analyses have been shown to render better resolution at species level. The utilization of these sequence – structural features are gaining popularity in fungal identification and are widely referred to as ITS2 morphometric analysis or ribotyping (Sundaresan *et al.,* 2019; Flores-Vallejo *et al.,* 2020). Based on this rationale, in the present study endophytic fungi from three angiosperm plants *Lantana camara*, *Mangifera indica* and *Manilkara zapota* were documented and evaluated for their biological potentials.

## 2. Materials and Methods

### 2.1. Isolation of endophytic fungi

*Lantana camara* L. of Verbenacae, *Mangifera indica* L. of Anacardiaceae and *Manilkara zapota* (L.) P. Royen of Sapotaceae, were chosen for this study. Symptomless leaves were collected from Madurai Kamaraj University campus, and used for the isolation of endophyte fungi. Freshly collected leaves were washed in running water to remove dirt. Subsequently, leaves surfaces were disinfected to remove the resting microbial propagules and epiphytes, by washing in 70 % ethanol (5 seconds), followed by soaking in 4 % sodium hypochlorite (90 seconds) and then they were rinsed thrice (1 min each), in sterile water. The surface-sterilized leaves were cut into small pieces using a sterilized scalpel. Surface-sterilized leaf segments were placed in Petri dishes containing potato dextrose agar (PDA) supplemented with 50 μgmL^-1^ streptomycin and 50 μgmL^-1^ chloramphenicol. These plates were incubated at 25°C (± 2° C) with a 12 h light/ 12h dark cycle and observed for the emergence of fungal growth (3–7 days) (Sundaresan *et al.,* 2019). Pure cultures were raised from the emerging hyphal tips and used for further studies. Suitable leaf imprint control plates were maintained throughout the study to validate the surface sterilization process.

### 2.2. Molecular identification of fungi

Genomic DNA of axenic cultures (one representative from each of the 33 morphotypes) was extracted using the method described by Cenis (1992). Universal ITS primers (forward primer ITS1 (5’-TCCGTAGGTGAACCTGCGG-3’) and reverse primer ITS4 (5’-TCCTCCGCTTATTGATATGC-3’) (White *et al.,* 1990)) were used to amplify internal spacer region spanning the ITS1-5.8S-ITS2 segment. A 25μl reaction mixture comprised of 20ng genomic DNA, 12.5 μl of 2x DNA master mix (Amplicon), 1μl each of the forward and reverse primers (Sigma Aldrich). PCR amplification was performed in Biorad T100 instrument according to the following reaction conditions: 4 min at 94 °C for denaturation, 30 cycles each of 30 seconds at 94 °C for denaturation, 1min at 58.2 °C for annealing, 2 min at 72 °C for extension, and a final extension at 72 °C for 7min. The amplicons were verified on 1% agarose gels, purified and sequenced using same primers at Eurofins Pvt. Ltd, Bangalore, India. Sequences from both the reads were merged to get the full length sequences as detailed in Sundaresan *et al.,* (2019). They were used for identification the fungal endophytes through ITS2 ribotyping and phylogenetic analyses. Prior to ITS2 ribotyping, the complete ITS sequences were blast searched among sequences of type specimens available in NCBI database to identity the closest similar sequences. The closely related sequences were chosen for phylogenetic reconstruction through maximum likelihood method, with 1000 bootstrap iteration. Also, nucleotide substitution models best defining the dataset was chosen using the inbuilt options in MEGA X to construct the phylogenetic tree.

### 2.3. ITS2 ribotyping and Phylogenetic analysis

ITS2 database (http://its2.bioapps.biozentrum.uni-wuerzburg.de/) (Ankenbrand *et al.,* 2015) was employed to deduce the ITS2 regions and model their secondary structure. The dataset comprising of ITS2 sequence and secondary structure from all the sequences included in the dataset was exported into 4SALE v1.7.1 (Seibel *et al.,* 2006), for generating synchronous alignment of sequence and secondary structures. Also genera specific consensus secondary structures were modelled and CBCs were analyzed. The phylogenetic tree was reconstructed using Phangorn package implemented in the R framework as previously reported (Schliep 2011). The maximum Likelihood (ML) method with a General Time Reversible (GTR+I+G) substitution model was employed to construct the phylogenetic tree. Branch support values in phylograms were computed based on 1000 pseudoreplicates. The sequence data generated in the study were submitted in the NCBI database.

### 2.4. Extraction of bioactive metabolites

Axenic fungal isolates were cultivated in 200ml of M1D broth for the production of secondary metabolites. Agar plugs (5 mm diameter) containing mycelia were used as the inoculums and the inoculated flasks were incubated in static condition for 21days at 25 °C (± 2 °C) with 12 h light/12 h dark cycle. After 21days of incubation, the fungal culture fluid was filtered through four layers of filter paper to remove mycelia. The extra cellular fungal compounds in the culture filtrate were extracted with Dichloromethane (DCM) in ratio 1:2 V/V (Fungal extract: DCM respectively) (Gokul Raj *et al.,* 2015). The organic phase was collected and the solvent was then removed by evaporation under reduced pressure using rotary vacuum evaporator. A portion of dry solid residue was weighed and re-dissolved in DMSO/methanol for bioprospecting studies.

### 2.5. Antibacterial assay

The antibacterial activity of the test compounds was assessed against 5 different human pathogen bacterial strains; *Escherichia coli* MTCC 1687*, Pseudomonas aeruginosa* MTCC 1688*, Klebsiella aerogenes* MTCC 4031*, Salmonella typhi* A MTCC 733 and *Staphylococcus aureus* MTCC 7443. In accordance with National Committee for Clinical Laboratory Standards (NCCLS, 2009) (Clinical Laboratory Standards Institute 2009), broth micro dilution susceptibility assay was performed for the determination of minimum inhibitory concentration (MIC). Muller-Hinton broth was used to raise active overnight grown bacterial culture and also in subsequent tests for MIC. Dilutions of the fungal culture extracts (dissolved in 10% DMSO) were prepared in 96-well microtiter plates, following the additive two-fold drug dilution schema, to get final concentrations ranging from 7.8µg to 1000 µg/mL. Subsequently, each well was inoculated with 10μL of the pathogenic microorganism suspensions (pre-adjusted to 10^5^ colony forming units) and added with 100 μL of liquid culture media. Plates were incubated at 37°C for 24h; 15 μL of 0.01% resazurin was added as a colorimetric indicator of oxide reduction to characterize cell viability (Elshikh *et al.,* 2016). Then the microplates were re-incubated for 4 h, and the lowest concentration of the extract that inhibited microbial growth was recorded as the MIC. Each assay in this experiment was replicated three times.

### 2.6. Quantification of Phenols and Flavonoids

The total phenolic content of the four fungal extracts was determined by mixing 15 μL of fungal extract (1000 μg/mL of methanol) solution with 15 μL of Folin–Ciocalteu reagent and 60 μL of 7.5% Na_2_CO_3_. The reaction mixture was incubated for 5 min with intermittent agitation. Subsequently, the absorbance was measured at 700nm utilizing ELISA plate reader (Bio Rad, USA), against a blank without extract. The data were interpreted using a calibration curve of gallic acid (500 – 0 μg/mL, R^2^ = 0.97) expressed as gallic acid equivalents (µg GAE/g of fungal extract). The flavonoid contents were determined by diluting 0.5 mL of the fungal extract (1000 μg/mL of methanol) with 2 mL of distilled water and 150 µL of 5% NaNO_2_ solution. After 6 min incubation in room temperature, about 150 µL of AlCl_3_ solution (10%) was added to the mixture and incubated further for 6 min; thereafter, 2 mL of NaOH solution (4%) and 200 µL of distilled water were added to thoroughly mixed. The absorbance was measured at 510 nm using an UV/Vis spectrophotometer after incubation for 15 min and the data were interpreted using a calibration curve of quercetin (200 – 0 μg/mL, R^2^ = 0.96) and expressed as quercetin equivalents (µg QE/g of fungal extract) (Silva *et al.,* 2021).

### 2.7. DPPH radical scavenging activity

The antioxidant potential of the fungal extracts was determined as a measure of radical scavenging activity using the DPPH (2,2-diphenyl-1-picrylhydrazyl) method (Ballesteros *et al.,* 2015). About 25μl of fungal extract (7.8 – 500 μg/mL) in methanol was added to 200μl of DPPH (150μM) solution. The mixtures were kept aside in a dark area for 60 min and absorbance was measured at 515 nm using a microplate reader (Bio Rad, USA), against an equal amount of DPPH and methanol as a blank. The percentage of DPPH free radical scavenging was estimated using the equation:

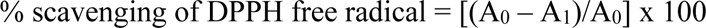

Where A_0_ = absorbance of the control and A_1_ = absorbance of the test extracts. Ascorbic acid in methanol was used as the positive control and were utilized for interpreting the radical scavenging potential of the fungal extracts.

### 2.8. Anticancer activity

#### 2.8.1. Cell line and culturing

Prostate cancer cell line PC3, was procured from cell repository at NCL, pune. The experiments were carried out on PC3 cell line cultured in Dulbecco’s modified Eagle medium (DMEM, Himedia) supplemented with 10% heat inactivated fetal bovine serum (FBS, Himedia), and 1% antibiotics cocktail (penicillin/streptomycin/fungizone (10,000 units/mL, 10,000 μg/mL, 25μg/mL). Cells were grown as monolayer in tissue culture flasks in humidified atmosphere under the conditions of 37°C with 5% CO_2_ gas.

#### 2.8.2. Cytotoxicity evaluation by MTT assay

Cytotoxic potential was evaluated by MTT (3-(4, 5-dimethylthiazolyl-2)-2, 5-diphenyltetrazolium bromide) assay (Gokul Raj *et al*., 2015). About 5×10^3^ cells per well were seeded into 96 well plates. The cells were treated with or without fungal metabolites (*C. gloeosporioides* EGJMP3, *C. karstii* EGJMP15 and *P. hymenocallidicola* EGJMP42) at different concentrations (10 – 100 μg/mL) and incubated for 24 and 48 h. Paclitaxel was used as positive control. At the end of incubation, 10 μl of MTT (5 mg/mL) was added in each well and incubated for 4 h. The purple color formazone crystals formed were dissolved in 100 μl of DMSO and observed at 570 nm using an ELISA plate reader (Bio Rad, USA). Optical density value was converted to percentage of viability by using the formula:

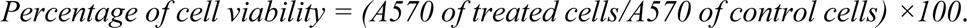

All experiments were conducted in triplicates, and the mean values were used in calculating percentage of cell viability and arriving at IC_50_.

#### 2.8.3. Analysis of cell cycle by flow cytometry

For cell cycle analysis, 1×10^6^ cells/mL were treated with fungal secondary metabolites at their IC_50_ values. After 24 h incubation, the cells were washed with 1X PBS and fixed with chilled 80% ethanol and kept for 2 h at 4°C. Prior to stain with 50 μg/mL propidium iodide, the cells were incubated for 1 h with 100 mg/mL of DNAse free RNAse A at 37°C (Kuriakose *et al.,* 2018). The cell cycle was analyzed with a BD FACS AriaIII flow cytometer.

### 2.9. GC-MS analysis

The metabolite profiles of the fungal extracts were analyzed by gas chromatography mass spectrometry (GC-MS) technique in Agilent GC 7890A / MS5975C equipped with Agilent DB5MS column (30m x 0.25mm x 0.5µm) and Helium gas (99.99% pure) at a flow rate of 1 ml/min as the carrier gas. The column temperature set at initial temperature of 50°C/ min was raised to 300°C through 12 °C /min and held for 2min. Sample injection volume of 1µL was used (split ratio 5:1) and the injection port base temperature was maintained at 250°C. For mass spectra an ionization voltage 70 eV was used and mass spectral scan range was set at 50-550(m/z). The compounds were identified using a mass spectral database search (National Institute of Standards and Technology, USA libraries) and categorized through a web based natural product classifier (https://npclassifier.ucsd.edu/#) (Kim *et al.,* 2021).

### 2.10. Statistical analysis

The results were expressed as mean ± standard deviation (SD). They were analyzed by one-way ANOVA with Tukey HSD post hoc test using OriginPro Version 9.8.0.200 software. A value of *p* < 0.05 was considered statistically significant.

## 3. Results

### 3.1. Fungal isolation

The twigs of the host plants investigated in this study and their taxonomic information were summarized in the **Fig. 1**. A total of 98 fungal isolates were documented from symptomless leaves of *Lantana camara*, *Mangifera indica* and *Manilkara zapota*. Among the three plants, 50 isolates were recorded from *Lantana camara*, and they were grouped into 11 morphotypes based on cultural characteristics to remove redundant cultures. About 33 isolates were recorded from *Mangifera indica* which were categorized into 16 morphotypes. Similarly, 15 isolates were recovered from *Manilkara zapota*, which were categorized into 6 morphotypes. A total of 33 diverse morphotypes were recognized and were represented in **Fig. 2**. They were subjected to molecular identification after extraction of genomic DNA for amplification and sequencing of ITS region.

**Fig. 1.**
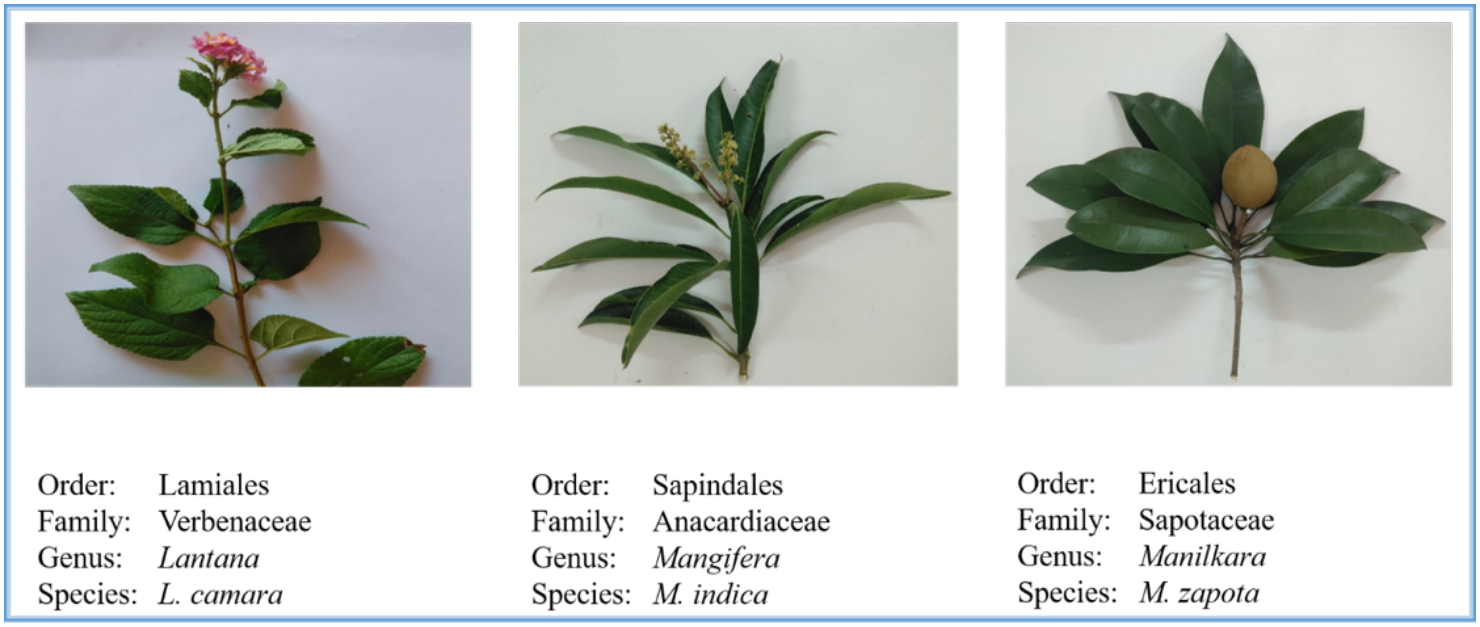
Twigs of the host plants investigated in this study.

**Fig. 2.**
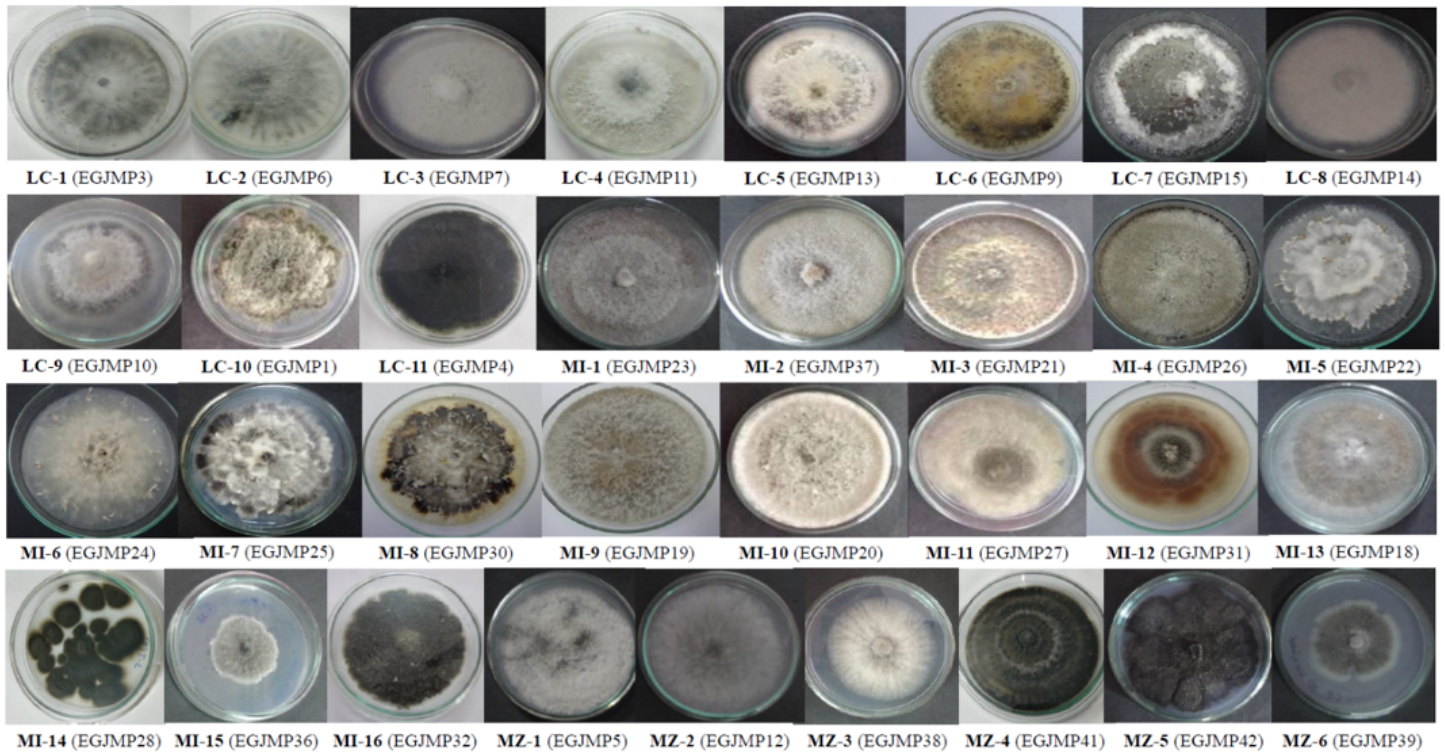
The representative isolates of the 33 morphotypes recognized in this study.

### 3.2. ITS based phylogenetic analysis

A maximum-likelihood tree was constructed for the generated ITS sequences and their closest matching references sequences retrieved from NCBI database. Among 24 nucleotide substitution models tested, Kimura2 + G model possessed the lowest BIC score of 40540.27, AICc score of 38611.79 and lnL −19093.2, hence was employed for maximum likelihood phylogenetic tree construction using MEGA X. All the sequences in the dataset were belonging to Ascomycota and formed distinct clades with higher bootstrap values. Among them, Sorodariomycetes class was represented by the members of the family Glomerellaceae (*Colletotrichum*), Xylariaceae (*Xylaria, Hypoxylon, Daldinia, Biscogniauxia*) and Trichosphaeriaceae (*Nigrospora*). Likewise, Dothidiomycetes were represented by members of Didymellaceae (*Epicoccum*), Pleosporaceae (*Setosphaeria*), Montagnulaceae (*Kalmusia*), Cladosporiacae (*Cladosporium*), Botryosphaeriaceae (*Pseudofusicoccum*) and Phyllostictaceae (*Phyllosticta/ Guignardia*). Zygomycetes (*Mucor*) members were included as an outgroup in the study (**Supplementary Fig. S1, S2, S3**).

### 3.3. ITS2 ribotyping

The ITS2 database was employed to extract and model the secondary structures of ITS2 regions and the nucleotide base composition of all our isolates was listed in **Table 1**. The length of the ITS2 region among the sequences of *Colletotrichum* was 158bp and four helices were recognized in their secondary structures (**Fig. 3A**). In CBC analysis, one CBC was recognized when sequences from *Colletotrichum gloeosporioides* complex were compared with *C. karstii* complex (**Supplementary Table S1**). This distinction was also recognized in the ITS2 sequence – secondary structure based phylogenetic reconstruction (**Fig. 3A**). Two distinct clades representing the *C. gloeosporioides* complex and *C. karstii* complex could be vividly recognized and were well supported by the bootstrap values. Similarly, the isolates of *Nigrospora* had about 155bp of ITS2 region and four helices in the secondary structure (**Fig. 3A**). In CBC analysis, *Nigrospora* sp. EGJMP18 formed one CBC against *N. oryzae* and *N. zimmermanii* (**Supplementary Table S1**). In ITS2 sequence – secondary structure based phylogenetic reconstruction, *Nigrospora* sp. EGJMP18 formed a well-supported (93%) clade with *N. vesicularis* (**Fig. 3A**).

**Fig. 3.**
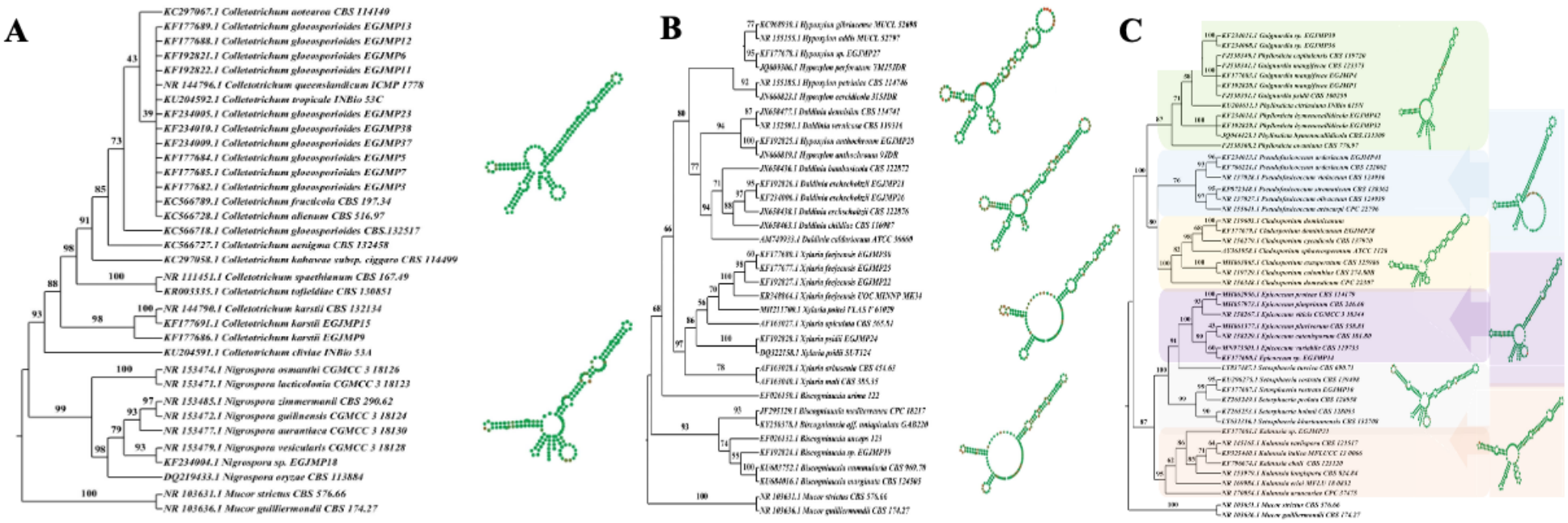
Maximum likelihood phylogenetic tree generated based on ITS2 sequence – secondary structure alignment with 1000 bootstrap iteration for the (A) Sorodariomycetes genera namely *Colletotrichum* and *Nigrospora*. (B) Sorodariomycetes genera belonging to Xylariaceae family, namely *Daldinia*, *Xylaria*, *Hypoxylon* and *Biscogniauxia*. (C) Dothideomycetes genera namely *Epicoccum* (Didymellaceae), *Setosphaeria* (Pleosporaceae), *Kalmusia* (Montagnulaceae), *Cladosporium* (Cladosporiacae), *Pseudofusicoccum* (Botryosphaeriaceae) and *Phyllosticta/ Guignardia* (Phyllostictaceae). Sequences of Mucor belonging to Zygomycetes were used as outgroup. Green spots of the genus specific consensus secondary structures show regions of conservations and spots in other colors represents the sites of variations accounting for interspecies variations.

**Table 1.**
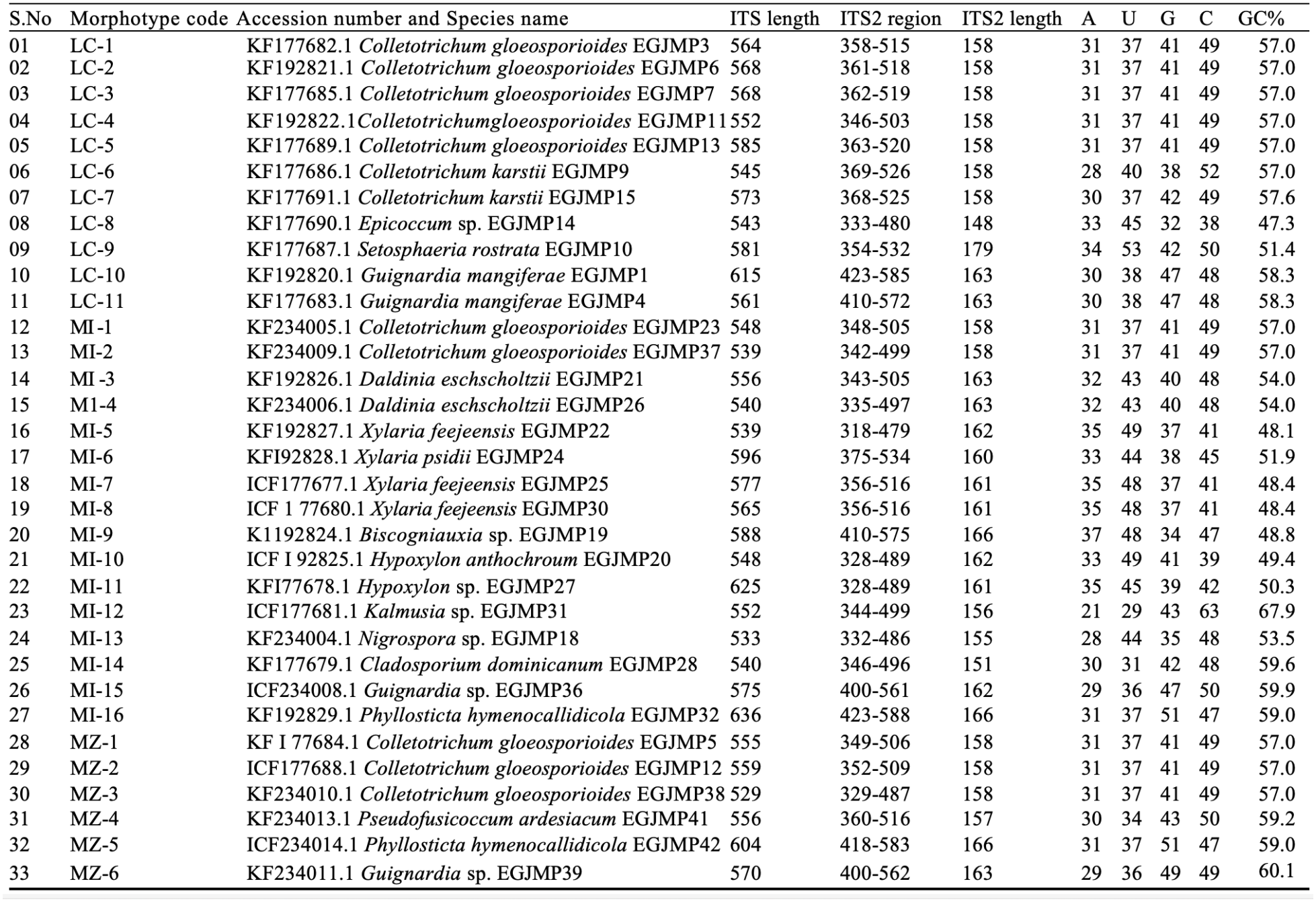
List of sequences generated in this study and their nucleotide base composition information.

| S.No | Morphotype code | Accession number and Species name | ITS length | ITS2 region | ITS2 length | A | U | G | C | GC% |
|---|---|---|---|---|---|---|---|---|---|---|
| 01 | LC-1 | KF177682.1 *Colletotrichum gloeosporioides* EGJMP3 | 564 | 358-515 | 158 | 31 | 37 | 41 | 49 | 57.0 |
| 02 | LC-2 | KF192821.1 *Colletotrichum gloeosporioides* EGJMP6 | 568 | 361-518 | 158 | 31 | 37 | 41 | 49 | 57.0 |
| 03 | LC-3 | KF177685.1 *Colletotrichum gloeosporioides* EGJMP7 | 568 | 362-519 | 158 | 31 | 37 | 41 | 49 | 57.0 |
| 04 | LC-4 | KF192822.1*Colletotrichumgloeosporioides* EGJMP11 | 552 | 346-503 | 158 | 31 | 37 | 41 | 49 | 57.0 |
| 05 | LC-5 | KF177689.1 *Colletotrichum gloeosporioides* EGJMP13 | 585 | 363-520 | 158 | 31 | 37 | 41 | 49 | 57.0 |
| 06 | LC-6 | KF177686.1 *Colletotrichum karstii* EGJMP9 | 545 | 369-526 | 158 | 28 | 40 | 38 | 52 | 57.0 |
| 07 | LC-7 | KF177691.1 *Colletotrichum karstii* EGJMP15 | 573 | 368-525 | 158 | 30 | 37 | 42 | 49 | 57.6 |
| 08 | LC-8 | KF177690.1 *Epicoccum* sp. EGJMP14 | 543 | 333-480 | 148 | 33 | 45 | 32 | 38 | 47.3 |
| 09 | LC-9 | KF177687.1 *Setosphaeria rostrata* EGJMP10 | 581 | 354-532 | 179 | 34 | 53 | 42 | 50 | 51.4 |
| 10 | LC-10 | KF192820.1 *Guignardia mangiferae* EGJMP1 | 615 | 423-585 | 163 | 30 | 38 | 47 | 48 | 58.3 |
| 11 | LC-11 | KF177683.1 *Guignardia mangiferae* EGJMP4 | 561 | 410-572 | 163 | 30 | 38 | 47 | 48 | 58.3 |
| 12 | MI -1 | KF234005.1 *Colletotrichum gloeosporioides* EGJMP23 | 548 | 348-505 | 158 | 31 | 37 | 41 | 49 | 57.0 |
| 13 | MI-2 | KF234009.1 *Colletotrichum gloeosporioides* EGJMP37 | 539 | 342-499 | 158 | 31 | 37 | 41 | 49 | 57.0 |
| 14 | MI -3 | KF192826.1 *Daldinia eschscholtzii* EGJMP21 | 556 | 343-505 | 163 | 32 | 43 | 40 | 48 | 54.0 |
| 15 | M1-4 | KF234006.1 *Daldinia eschscholtzii* EGJMP26 | 540 | 335-497 | 163 | 32 | 43 | 40 | 48 | 54.0 |
| 16 | MI-5 | KF192827.1 *Xylaria feejeensis* EGJMP22 | 539 | 318-479 | 162 | 35 | 49 | 37 | 41 | 48.1 |
| 17 | MI-6 | KFI92828.1 *Xylaria psidii* EGJMP24 | 596 | 375-534 | 160 | 33 | 44 | 38 | 45 | 51.9 |
| 18 | MI-7 | ICF177677.1 *Xylaria feejeensis* EGJMP25 | 577 | 356-516 | 161 | 35 | 48 | 37 | 41 | 48.4 |
| 19 | MI-8 | ICF 1 77680.1 *Xylaria feejeensis* EGJMP30 | 565 | 356-516 | 161 | 35 | 48 | 37 | 41 | 48.4 |
| 20 | MI-9 | K1192824.1 *Biscogniauxia* sp. EGJMP19 | 588 | 410-575 | 166 | 37 | 48 | 34 | 47 | 48.8 |
| 21 | MI-10 | ICF I 92825.1 *Hypoxylon anthochroum* EGJMP20 | 548 | 328-489 | 162 | 33 | 49 | 41 | 39 | 49.4 |
| 22 | MI-11 | KFI77678.1 *Hypoxylon* sp. EGJMP27 | 625 | 328-489 | 161 | 35 | 45 | 39 | 42 | 50.3 |
| 23 | MI-12 | ICF177681.1 *Kalmusia* sp. EGJMP31 | 552 | 344-499 | 156 | 21 | 29 | 43 | 63 | 67.9 |
| 24 | MI-13 | KF234004.1 *Nigrospora* sp. EGJMP18 | 533 | 332-486 | 155 | 28 | 44 | 35 | 48 | 53.5 |
| 25 | MI-14 | KF177679.1 *Cladosporium dominicanum* EGJMP28 | 540 | 346-496 | 151 | 30 | 31 | 42 | 48 | 59.6 |
| 26 | MI-15 | ICF234008.1 *Guignardia* sp. EGJMP36 | 575 | 400-561 | 162 | 29 | 36 | 47 | 50 | 59.9 |
| 27 | MI-16 | KF192829.1 *Phyllosticta hymenocallidicola* EGJMP32 | 636 | 423-588 | 166 | 31 | 37 | 51 | 47 | 59.0 |
| 28 | MZ-1 | KF I 77684.1 *Colletotrichum gloeosporioides* EGJMP5 | 555 | 349-506 | 158 | 31 | 37 | 41 | 49 | 57.0 |
| 29 | MZ-2 | ICF177688.1 *Colletotrichum gloeosporioides* EGJMP12 | 559 | 352-509 | 158 | 31 | 37 | 41 | 49 | 57.0 |
| 30 | MZ-3 | KF234010.1 *Colletotrichum gloeosporioides* EGJMP38 | 529 | 329-487 | 158 | 31 | 37 | 41 | 49 | 57.0 |
| 31 | MZ-4 | KF234013.1 *Pseudofusicoccum ardesiacum* EGJMP41 | 556 | 360-516 | 157 | 30 | 34 | 43 | 50 | 59.2 |
| 32 | MZ-5 | ICF234014.1 *Phyllosticta hymenocallidicola* EGJMP42 | 604 | 418-583 | 166 | 31 | 37 | 51 | 47 | 59.0 |
| 33 | MZ-6 | KF234011.1 *Guignardia* sp. EGJMP39 | 570 | 400-562 | 163 | 29 | 36 | 49 | 49 | 60.1 |

Among Xylariaceae, in the case of *Hypoxylon,* and *Daldinia*, ITS2 region length was ranging between 161 – 163bp and their secondary structures also possessed four helices. *Daldinia*members formed well-supported clades in the ITS2 sequence – secondary structure based phylogenetic tree (**Fig. 3B**). Among *Hypoxylon*, *H. anthochroum* EGJMP20 formed CBCs with other *Hypoxylon* species included in the study (**Supplementary Table S2**) and formed a distinct clade. *Hypoxylon* sp. EGJMP27 formed CBCs with most of the *Hypoxylon* species included in the study, except *H. gibriacense* and also formed a well-supported clade with *H. perforatum*. Among *Xylaria,* the length of the ITS2 region was ranging between 160 – 162bp. Their consensus secondary structures possessed three helices and CBCs were prominently observed between most species pairs compared (**Supplementary Table S2**). They formed well supported clades in the phylogentic tree (**Fig. 3B**). Likewise, in *Biscogniauxia,* the ITS2 region ranged about 166bp and its secondary structure was also formed of three helices. Although, CBCs were observed among most species pairs, *Biscogniauxia* sp. EGJMP19 formed no CBC with *B. anceps* (**Supplementary Table S2**). Also, the variations in sequence-secondary structure rendered it to resolve as a distinct node (**Fig. 3B**).

Among the Dothidiomycetes genera, the length of the ITS2 region in *Phyllosticta/ Guignardia* was ranging between 162 – 166bp. Four helices were recognized in their secondary structures and CBCs were observed among the species pairs investigated (**Supplementary Table S3**). One CBC was observed between *P. hymenocallidicola* and *G. mangiferae* complex. They formed well-supported clades in the ITS2 sequence – secondary structure based phylogenetic tree (**Fig. 3C**). Also, *Guignardia* sp. EGJMP36 and *Guignardia* sp. EGJMP39 shared similarities and manifested CBCs with other species included in the study. They got resolved into a well-supported distinct sub-clade. In *Epicoccum*, the ITS2 region was relatively small, ranging about 148bp. The secondary structure possessed four helices and no CBCs could be discerned among the species pairs investigated (**Supplementary Table S3**). They formed well supported clades in the phylogenetic tree (**Fig. 3C**). Among the analyzed sequences in our dataset, *Setosphaeria* had relatively longest ITS2 region ranging about 179bp. They also formed four helical secondary structures and most species combinations lacked CBCs except when compared with *S. turcica* (**Supplementary Table S3**). Nevertheless, they formed well supported in the phylogenetic tree (**Fig. 3C**). Among *Kalmusia* and *Cladosporium* too, four helical secondary structures were observed and their ITS2 region was about 156 and 151bp respectively. No CBCs could be discerned among the species pairs of *Kalmusia* (**Supplementary Table S3**), nevertheless they formed well supported clades in the phylogenetic tree (**Fig. 3C**). *Kalmusia* sp. EGJMP31 was observed to form a distinct sub-clade. In the *Cladosporium*, *C. dominicanum* EGJMP28 formed no CBC with most sequences except *C. exasperatum* and *C. colombiae* (**Supplementary Table S3**). The ITS2 region of *Pseudofusicoccum* ranged about 157bp and possessed three helical consensus secondary structures. Also, no CBCs could be discerned among the species pairs compared (**Supplementary Table S3**). They also formed well supported clades (**Fig. 3C**).

### 3.4. Antibacterial activity

Among the DCM extracts of 33 isolates, 28 fungal extracts inhibited at least one test pathogen. The antibacterial assay results were summarized in **Fig. 4A** and **4B**. DCM extracts of 18 isolates exhibited antibacterial activity against *E. coli*, while extracts of 12 isolates were effective against *K. aerogenes.* Similarly, extracts of 11 isolates inhibited *S. typhi* A. Likewise, *S. pneumonia* and *S. aureus* was effectively inhibited by extracts of 18 and 13 isolates respectively. Three fungal extracts namely *C. gloeosporioides* EGJMP3, *C. karstii* EGJMP15 and *P. hymenocallidicola* EGJMP42 were found to inhibit all the tested pathogens. The MIC values recorded for the *C. gloeosporioides* EGJMP3 extracts against test pathogens ranged between 62.5 to 1000 μg/mL and the efficacy against the test organisms was in the following order *S. aureus > S. pneumonia > E. coli ≥ K. pneumonia* > *S. typhi* A. Similarly, the MIC values of *C. karstii* EGJMP15 ranged between 7.8 to 62.5 μg/mL and the order of efficacy against the test pathogens was *S. pneumonia > S. aureus > E. coli* > *K. pneumonia ≥ S. typhi* A. Likewise, the MIC values of *P. hymenocallidicola* EGJMP42 ranged between 15.6 to 62.5 μg/mL and the order of efficacy against the test pathogens was *S. aureus > S. pneumonia ≥ E. coli* > *K. pneumonia ≥ S. typhi* A. Among the three extracts exhibiting broad spectrum activity, *C. karstii* EGJMP 15 and *P. hymenocallidicola* EGJMP42 were performing far better and had lowest MIC values against both, gram-positive and gram-negative bacteria.

**Fig. 4.**
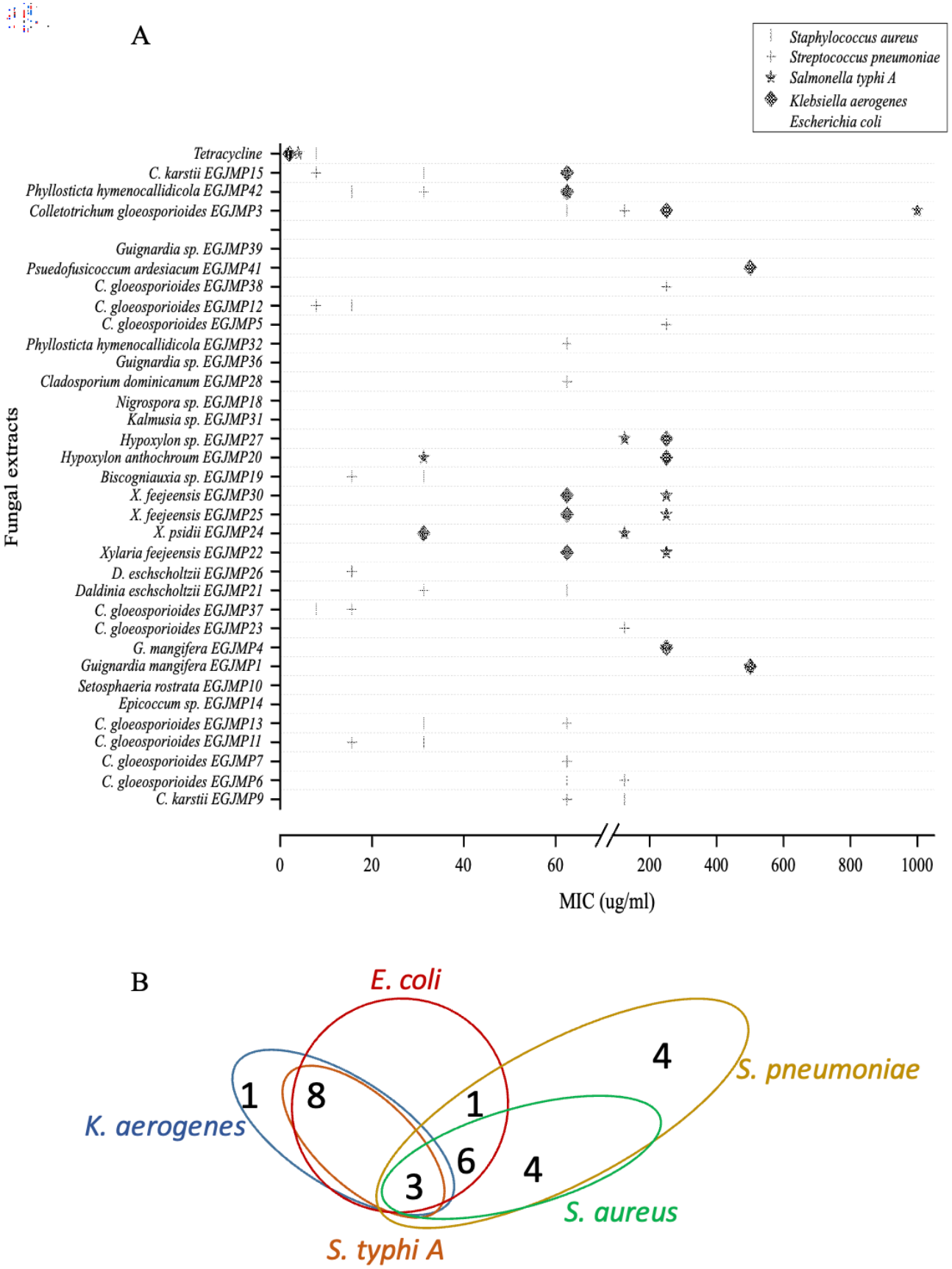
(A) Graphical representation of the distribution of MIC values for the fungal extracts tested against five test pathogens (B) Venn diagram summarizing the antibacterial activity exerted by the fungal extracts.

### 3.5. Phenolic and Flavonoid content

The total phenol and flavonoid content in the three fungal extracts exhibiting broad spectrum antibiotic potential were tabulated in **Table 2**. *P. hymenocallidicola* EGJMP42 had significantly higher levels of phenol equivalents than the other two extracts analyzed. Similarly, *C. karstii* EGJMP15 had significantly higher levels of flavonoids content, which was followed by the extracts of *P. hymenocallidicola* EGJMP42 and *C. gloeosporioides* EGJMP3 respectively.

**Table 2.** Bioactive potentials of three fungal culture filtrates (DCM extract) which exhibited broad spectrum antimicrobial activity.

| **Fungal extract** | **Total Phenol<br>(µg GAE/g of fungal extract)** | **Flavonoid<br>(µg QE/g of fungal extract)** | **DPPH assay IC<sub>50</sub>** | **Cytotoxicity against PC3 cells (MTT assay) IC<sub>50</sub> at 24h** |
|---|---|---|---|---|
| *C. gloeosporioides* EGJMP3 | 0.29 ± 0.008 | 0.12 ± 0.003 | 100.56 ± 2.35 | 414.36 ± 8.67 |
| *C. karstii* EGJMP15 | 0.16 ± 0.038 | 0.49 ± 0.009 | 44.54 ± 3.87 | 70.33 ± 5.24 |
| *P. hymenocallidicola* EGJMP42 | 0.65 ± 0.057 | 0.28 ± 0.015 | 78.38 ± 1.96 | 129.18 ± 3.92 |

### 3.6. Antioxidant activity

The free radical scavenging potential of the fungal extracts determined through DPPH assay has been a widely used measure of its antioxidant potential. The DPPH radical scavenging potential of the fungal extracts was depicted in **Fig. 5**. *C. gloeosporioides* EGJMP3, *C. karstii* EGJMP15 and *P. hymenocallidicola* EGJMP42 extracts were documented to possess good antioxidant potential. The IC_50_ values were determined to be 100.56 ± 2.35 μg/mL, 44.54 ± 3.87 μg/mL and 78.38 ± 1.96 μg/mL for *C. gloeosporioides* EGJMP3, *C. karstii* EGJMP15 and *P. hymenocallidicola* EGJMP42 extracts respectively (**Table 2**).

**Fig. 5.**
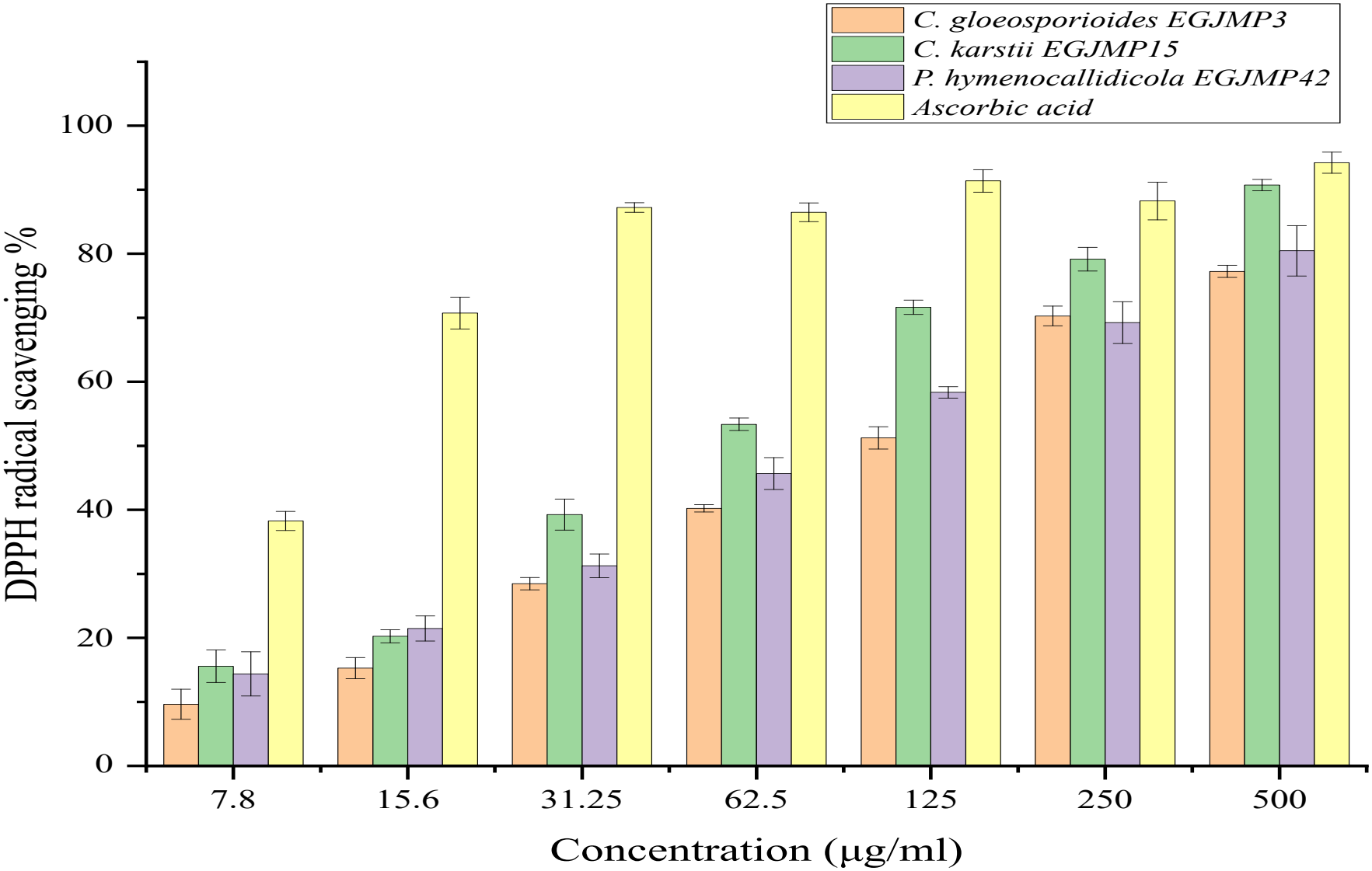
Graphical representation of the free radical scavenging potential of the fungal extracts.

### 3.7. Cytotoxicity study against PC3 cell line

A MTT reduction-based cell viability assay was performed against PC3 cell lines to ascertain the cytotoxic potential of DCM extracts of *C. gloeosporioides* EGJMP3, *C. karstii* EGJMP15 and *P. hymenocallidicola* EGJMP42 (**Fig. 6**). The IC_50_ values determined were presented in **Table 2**. The IC_50_ values of *C. gloeosporioides* EGJMP3 extract were 414.36 ± 8.67 and 303.13 ± 2.69 μg/ml at 24h and 48h respectively. The IC_50_ values were determined as 70.33 ± 5.24 μg/mL and 39.48 ± 1.95 μg/mL for *C. karstii* EGJMP15 extract at 24h and 48h respectively, while IC_50_ values of *P. hymenocallidicola* EGJMP42 extract was ascertained to be 129.18 ± 3.92 μg/mL and 67.49 ± 1.4 μg/mL at 24h and 48h respectively. Based on the IC_50_ values, the extracts of *C. karstii* EGJMP15 and *P. hymenocallidicola* EGJMP42 were more potent than the extract of *C. gloeosporioides* EGJMP3.

**Fig. 6.**
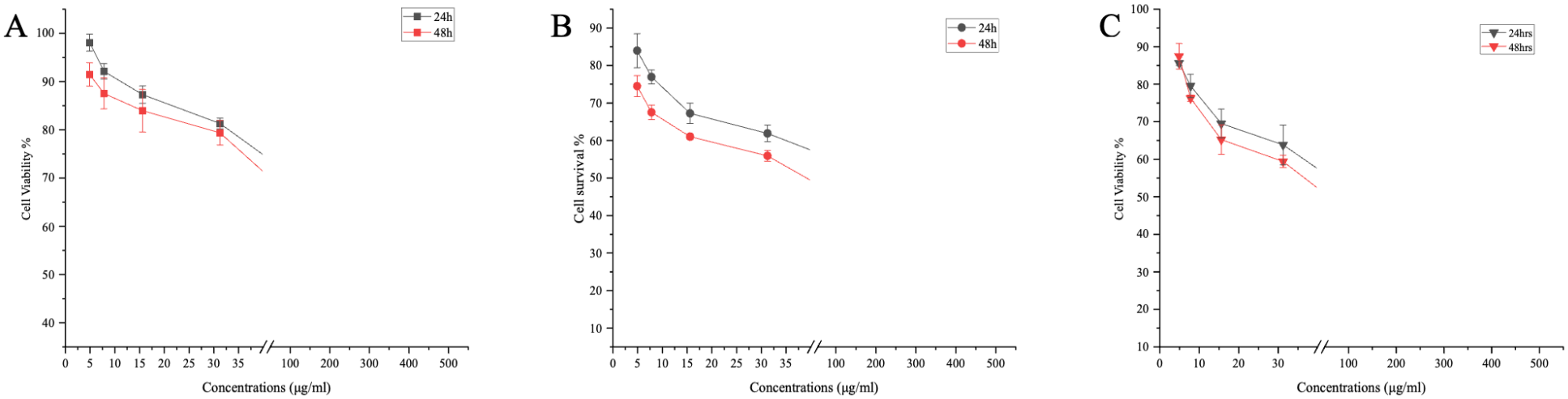
graphical representation of the minimal inhibitory concentration of the fungal extracts determined through MTT assay. (A) *C. gloeosporioides* EGJMP3 (B) *C. karstii* EGJMP15 and (C) *P. hymenocallidicola* EGMP42.

On treating the cells with test compounds at the IC_50_ concentration, alterations in the morphology of cells were prominently observed. The cells shrunk, appeared spherical and exhibited restricted cell spreading pattern. In cell cycle analysis, cell cycle arrest in the S phase was witnessed, in addition a prominent increase of Sub G1 population on treatment with *C. karstii* EGJMP15 and *P. hymenocallidicola* EGJMP42 extracts depicts the accumulation of dead cell population due to cytotoxicity (**Fig. 7**).

**Fig. 7.**
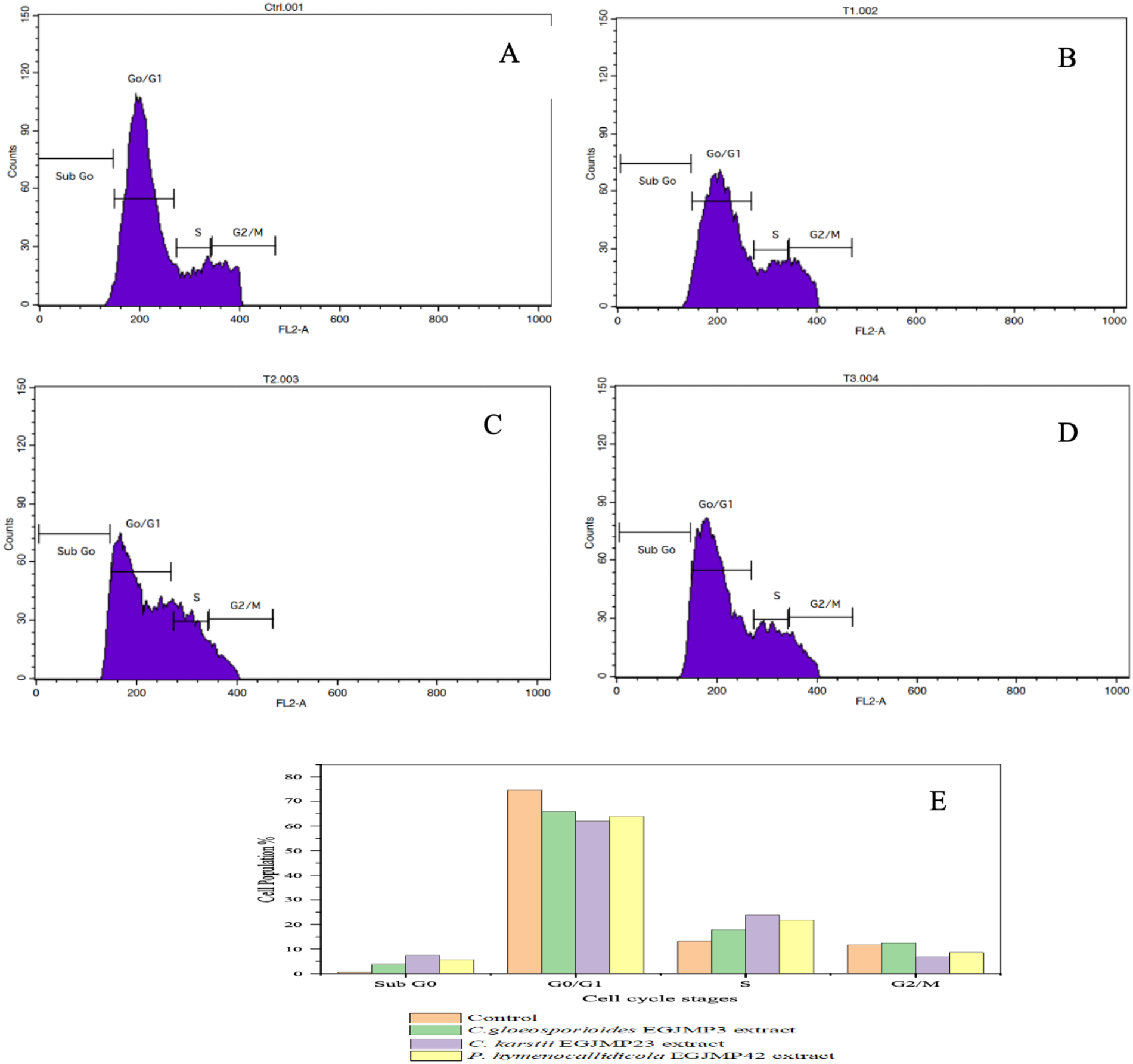
Cell cycle analysis upon exposure to fungal extracts. (A) Control (B) *C. gloeosporioides* EGJMP3 (C) *C. karstii* EGJMP15 (D) *P. hymenocallidicola* EGMP42 and (E) summary of the cell populations in each cell cycle stages.

### 3.8. GC-MS analysis

The GC-MS chromatogram of the fungal extracts is depicted in the **Fig. 8**. The spectral features of the peaks were matched with the compounds catalogued in the NIST library and further subjected to classification based on the chemistry of natural products through NPclassfier algorithm. Broadly the metabolites identified in this study were grouped to six pathways namely, alkaloids, amino acids - peptides, fatty acids, shikimates - phenylpropanoids, polyketides and terpenoids (**Table 3** - **8**). Furthermore, few metabolites were not effectively categorized hence were grouped as unclassified (**Supplementary Table S4**). Among the three fungal extracts analyzed, *C. gloeosporioides* EGJMP3 had highest percentage of metabolites from fatty acid and terpenoid pathways. *C. karstii* EGJMP15 had highest percentage of metabolites belonging to alkaloids, polyketides and unclassified group. *P. hymenocallidicola* EGJMP42 ranked at the top with the metabolites belonging to shikimates – phenylpropanoids and amino acids – peptides pathways.

**Fig. 8.**
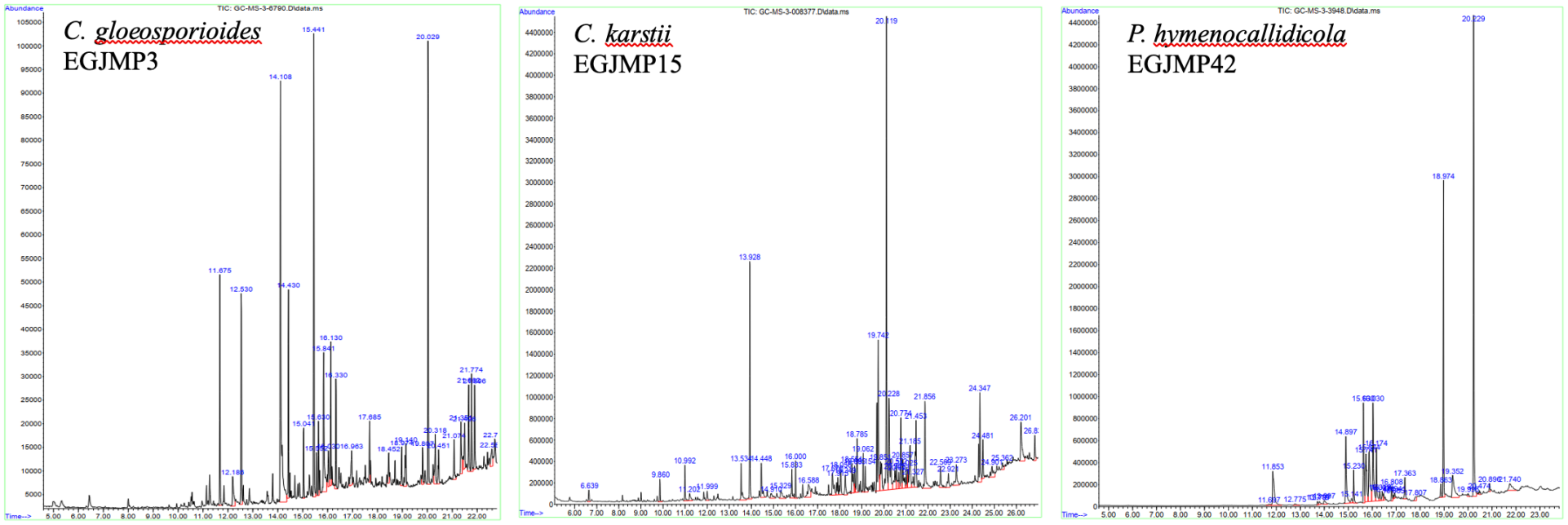
GC-MS spectrum of the fungal extracts. (A) *C. gloeosporioides* EGJMP3 (B) *C. karstii* EGJMP15 and (C) *P. hymenocallidicola* EGMP42.

**Table 3.** The alkaloids pathway metabolites recognized from GCMS spectra of the fungal extracts.

| **Alkaloids** | ***C. gloeosporioides* EGJMP3** | ***C. karstii* EGJMP15** | ***P. hymenocallidicola* EGJMP42** |
|---|---|---|---|
|  | **1A**<br>**2A**<br>**3A** | **4A**<br>**5A**<br>**6A** | **7A**<br>**8A**<br>**9A** |

**1T**: 7,9-Di-tert-butyl-1-oxaspiro(4,5)deca-6,9-diene-2,8-dione; **2T**: 2,5-di-tert-Butyl-1,4-benzoquinone; **3T**: Squalene; **4T**: Benzoic acid, 4-(3-hydroxy-3-methyl-1-butynyl)-, methyl ester; **5T**: Cyclohexanol, 5-methyl-2-(1-methylethyl)-, phosphite (3:1), stereoisomer; **6T**: Ethanone, 1-(2-ethyl-4,5-dimethyl-1,3,2-dioxaborolan-4-yl)-; **7T**: 3-Hydroxy-12-keto-18-norcholanic acid; **8T**: 2-Cyclohexen-1-one, 4-(1-methylethyl)-; **9T**: 3-Cyclohexene-1-acetaldehyde,.alpha.,4-dimethyl-; **10T**: S-Indacene, 1,2,3,5,6,7-hexahydro-1,1,5,5-tetramethyl-4,8-bis(3-methylbutyl)-

**Table 4.** The amino acids – peptides pathway metabolites recognized from GCMS spectra of the fungal extracts.

| **Amino acid - Peptides** | ***C. gloeosporioides* EGJMP3** | ***C. karstii* EGJMP15** | ***P. hymenocallidicola* EGJMP42** |
|---|---|---|---|
|  |  | **1AAP**<br>**2AAP**<br>**3AAP** | **1AAP**<br>**4AAP** |

**1AAP**: L-Proline, N-valeryl-, hexyl ester; **2AAP**: Pyrrolo[1,2-a] pyrazine-1,4-dione, hexahydro-3-(2-methylpropyl)-; **3AAP**: Benzoic acid, 3-amino-, methyl ester; **4AAP**: Pyrrolo[1,2-a] pyrazine-1,4-dione, hexahydro-3-(phenylmethyl)-

**Table 5.**
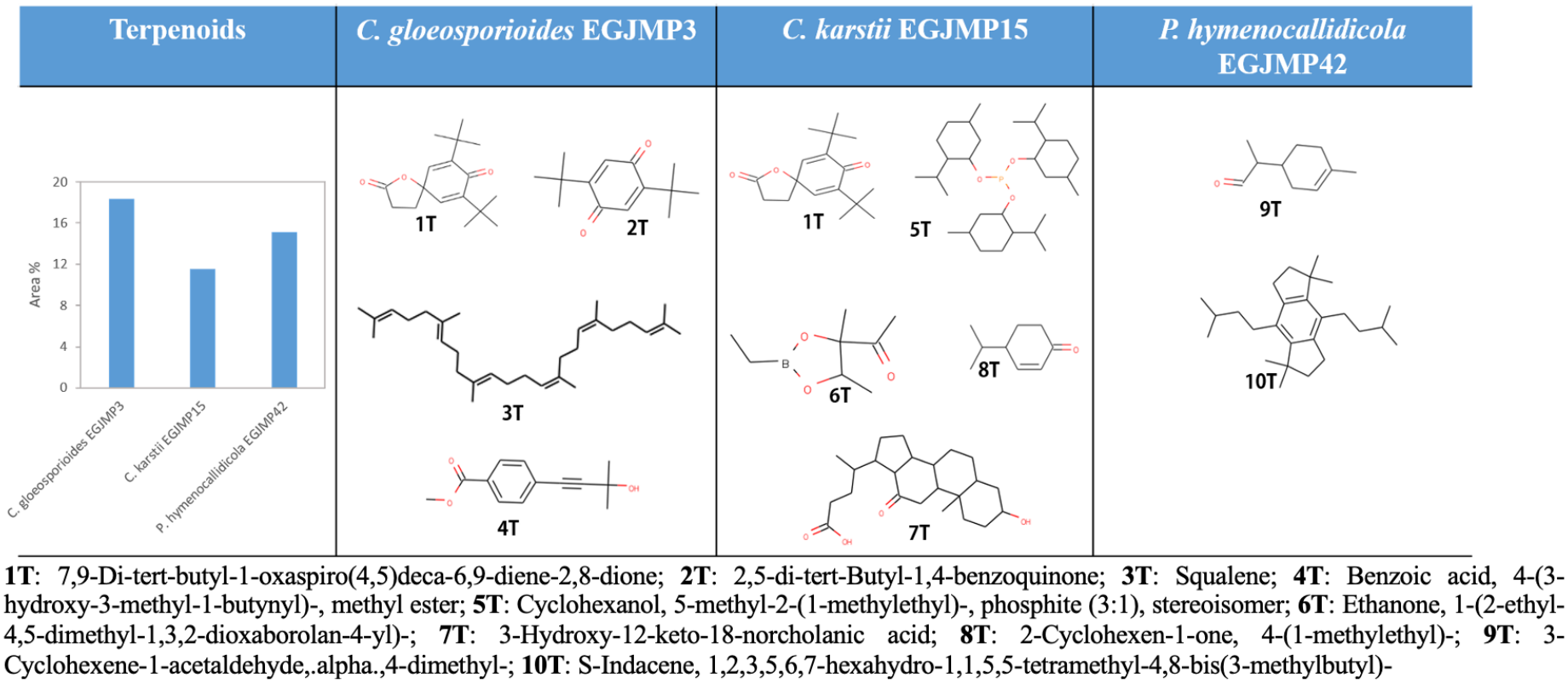
The terpenoids pathway metabolites recognized from GCMS spectra of the fungal extracts.

| **Terpenoids** | ***C. gloeosporioides* EGJMP3** | ***C. karstii* EGJMP15** | ***P. hymenocallidicola* EGJMP42** |
|---|---|---|---|
| Area %<br>20<br>16<br>12<br>8<br>4<br>0<br>C. gloeosporioides EGJMP3<br>C. karstii EGJMP15<br>P. hymenocallidicola EGJMP42 | **1T**<br>**2T**<br>**3T**<br>**4T** | **1T**<br>**5T**<br>**6T**<br>**8T**<br>**7T** | **9T**<br>**10T** |

**1T**: 7,9-Di-tert-butyl-1-oxaspiro(4,5)deca-6,9-diene-2,8-dione; **2T**: 2,5-di-tert-Butyl-1,4-benzoquinone; **3T**: Squalene; **4T**: Benzoic acid, 4-(3-hydroxy-3-methyl-1-butynyl)-, methyl ester; **5T**: Cyclohexanol, 5-methyl-2-(1-methylethyl)-, phosphite (3:1), stereoisomer; **6T**: Ethanone, 1-(2-ethyl-4,5-dimethyl-1,3,2-dioxaborolan-4-yl)-; **7T**: 3-Hydroxy-12-keto-18-norcholanic acid; **8T**: 2-Cyclohexen-1-one, 4-(1-methylethyl)-; **9T**: 3-Cyclohexene-1-acetaldehyde,.alpha.,4-dimethyl-; **10T**: S-Indacene, 1,2,3,5,6,7-hexahydro-1,1,5,5-tetramethyl-4,8-bis(3-methylbutyl)-

**Table 6.**
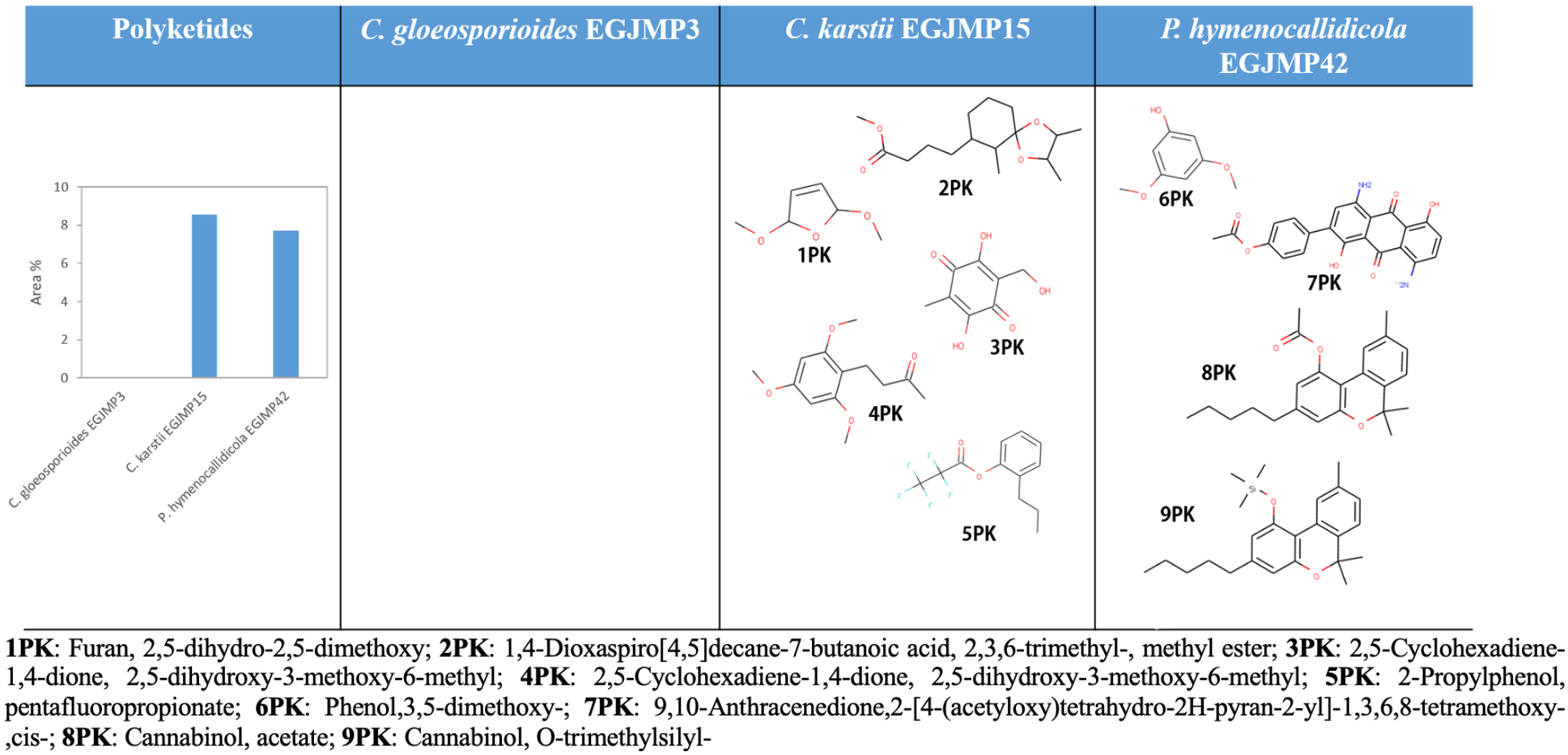
The polyketides pathway metabolites recognized from GCMS spectra of the fungal extracts.

| **Polyketides** | ***C. gloeosporioides* EGJMP3** | ***C. karstii* EGJMP15** | ***P. hymenocallidicola* EGJMP42** |
|---|---|---|---|
| Area %<br>10<br>8<br>6<br>4<br>2<br>0<br>C. gloeosporioides EGJMP3<br>C. karstii EGJMP15<br>P. hymenocallidicola EGJMP42 |  | **2PK**<br>**1PK**<br>**3PK**<br>**4PK**<br>**5PK** | **6PK**<br>**7PK**<br>**8PK**<br>**9PK** |

**1PK**: Furan, 2,5-dihydro-2,5-dimethoxy; **2PK**: 1,4-Dioxaspiro[4,5]decane-7-butanoic acid, 2,3,6-trimethyl-, methyl ester; **3PK**: 2,5-Cyclohexadiene-1,4-dione, 2,5-dihydroxy-3-methoxy-6-methyl; **4PK**: 2,5-Cyclohexadiene-1,4-dione, 2,5-dihydroxy-3-methoxy-6-methyl; **5PK**: 2-Propylphenol, pentafluoropropionate; **6PK**: Phenol,3,5-dimethoxy-; **7PK**: 9,10-Anthracenedione,2-[4-(acetyloxy)tetrahydro-2H-pyran-2-yl]-1,3,6,8-tetramethoxy-,cis-; **8PK**: Cannabinol, acetate; **9PK**: Cannabinol, O-trimethylsilyl-

**Table 7.**
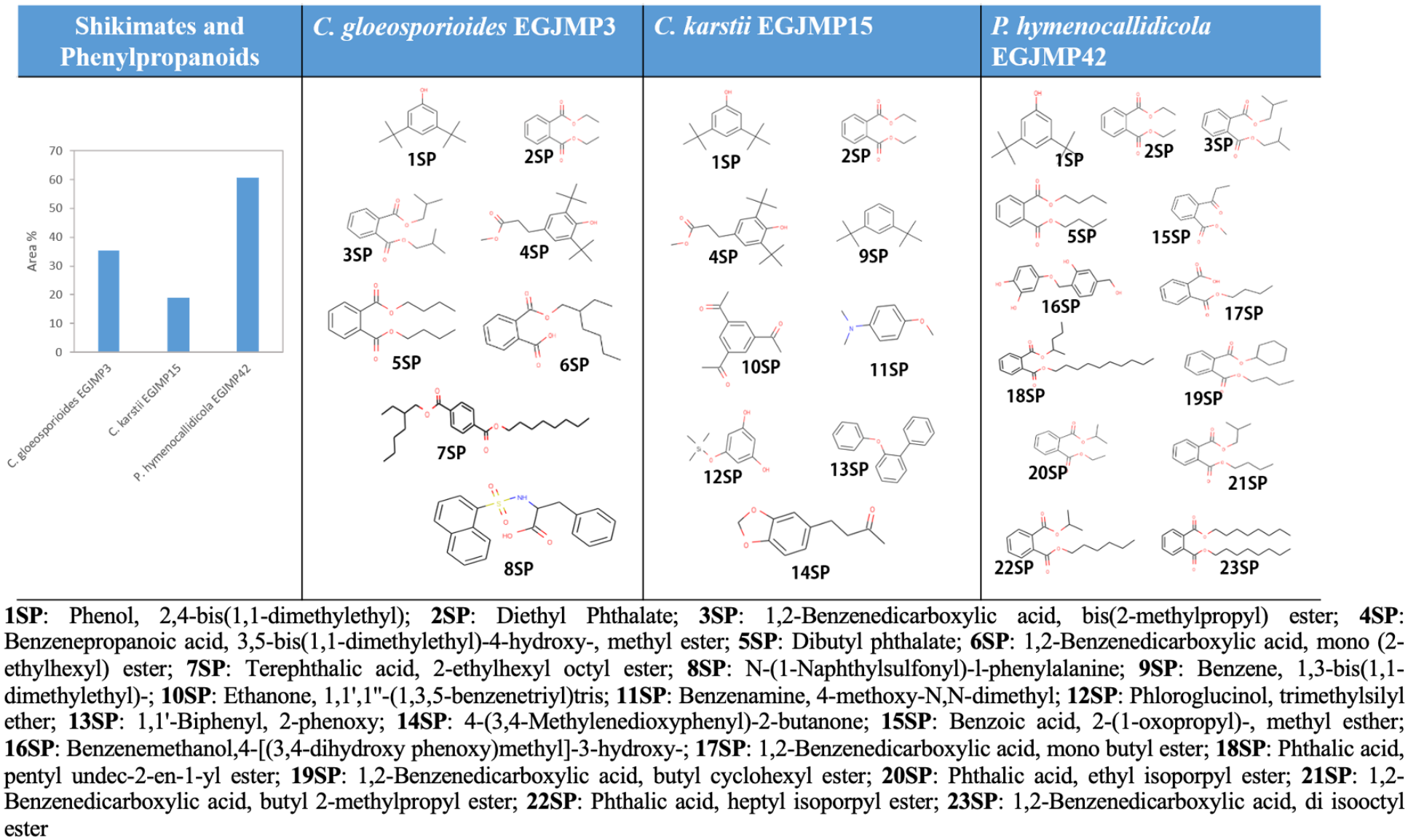
The Shikimates – Phenylpropanoids pathway metabolites recognized from GCMS spectra of the fungal extracts.

| **Shikimates and Phenylpropanoids** | ***C. gloeosporioides* EGJMP3** | ***C. karstii* EGJMP15** | ***P. hymenocallidicola* EGJMP42** |
|---|---|---|---|
| Area %<br>70<br>60<br>50<br>40<br>30<br>20<br>10<br>0<br>C. gloeosporioides EGJMP3<br>C. karstii EGJMP15<br>P. hymenocallidicola EGJMP42 | **1SP** **2SP**<br>**3SP** **4SP**<br>**5SP** **6SP**<br>**7SP**<br>**8SP** | **1SP** **2SP**<br>**4SP** **9SP**<br>**10SP** **11SP**<br>**12SP** **13SP**<br>**14SP** | **1SP** **2SP** **3SP**<br>**5SP** **15SP**<br>**16SP** **17SP**<br>**18SP** **19SP**<br>**20SP** **21SP**<br>**22SP** **23SP** |

**1SP**: Phenol, 2,4-bis(1,1-dimethylethyl); **2SP**: Diethyl Phthalate; **3SP**: 1,2-Benzenedicarboxylic acid, bis(2-methylpropyl) ester; **4SP**: Benzenepropanoic acid, 3,5-bis(1,1-dimethylethyl)-4-hydroxy-, methyl ester; **5SP**: Dibutyl phthalate; **6SP**: 1,2-Benzenedicarboxylic acid, mono (2-ethylhexyl) ester; **7SP**: Terephthalic acid, 2-ethylhexyl octyl ester; **8SP**: N-(1-Naphthylsulfonyl)-l-phenylalanine; **9SP**: Benzene, 1,3-bis(1,1-dimethylethyl)-; **10SP**: Ethanone, 1,1',1''-(1,3,5-benzenetriyl)tris; **11SP**: Benzenamine, 4-methoxy-N,N-dimethyl; **12SP**: Phloroglucinol, trimethylsilyl ether; **13SP**: 1,1'-Biphenyl, 2-phenoxy; **14SP**: 4-(3,4-Methylenedioxyphenyl)-2-butanone; **15SP**: Benzoic acid, 2-(1-oxopropyl)-, methyl esther; **16SP**: Benzenemethanol,4-[(3,4-dihydroxy phenoxy)methyl]-3-hydroxy-; **17SP**: 1,2-Benzenedicarboxylic acid, mono butyl ester; **18SP**: Phthalic acid, pentyl undec-2-en-1-yl ester; **19SP**: 1,2-Benzenedicarboxylic acid, butyl cyclohexyl ester; **20SP**: Phthalic acid, ethyl isoporpyl ester; **21SP**: 1,2-Benzenedicarboxylic acid, butyl 2-methylpropyl ester; **22SP**: Phthalic acid, heptyl isoporpyl ester; **23SP**: 1,2-Benzenedicarboxylic acid, di isooctyl ester

**Table 8.**
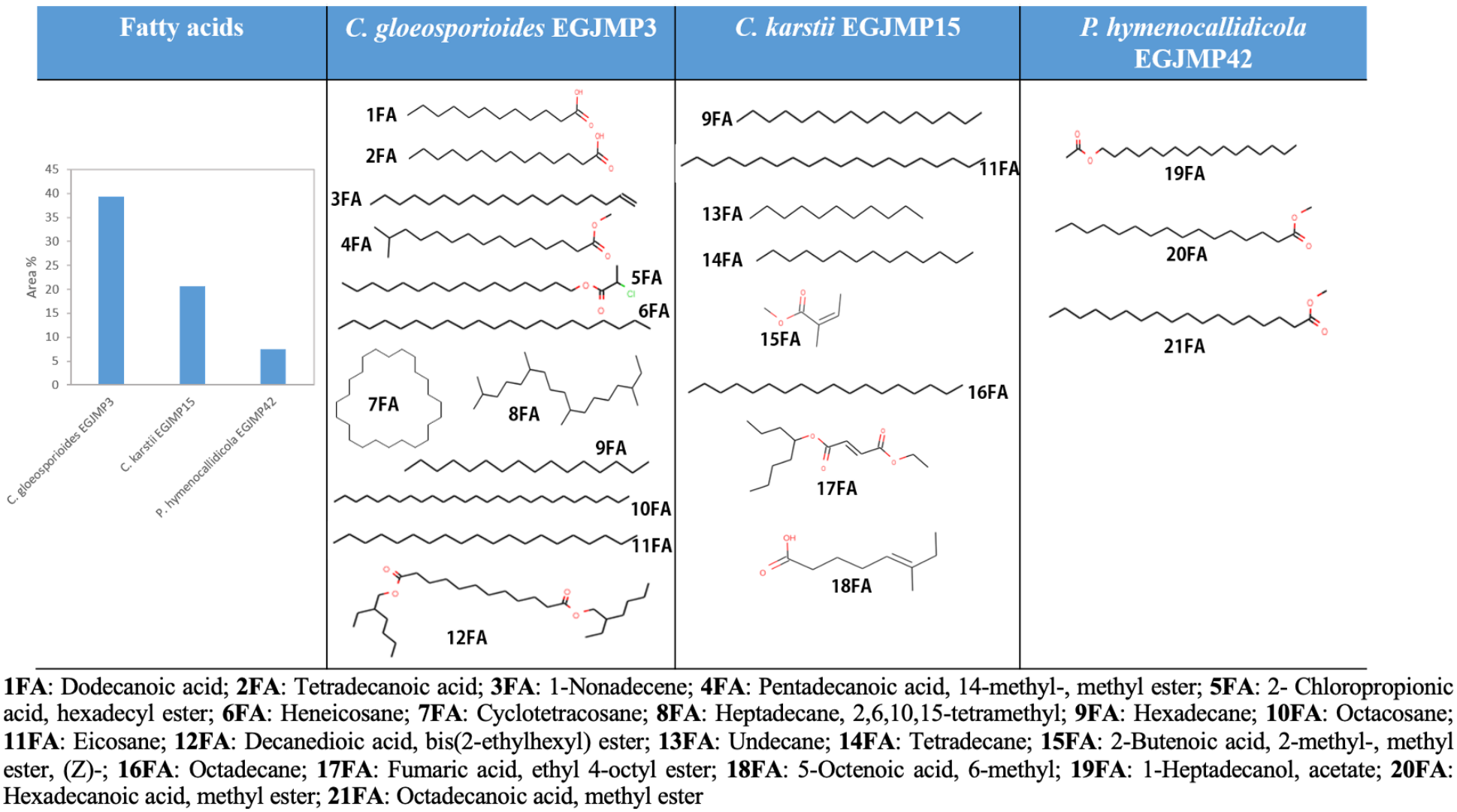
The fatty acids pathway metabolites recognized from GCMS spectra of the fungal extracts.

| **Fatty acids** | ***C. gloeosporioides* EGJMP3** | ***C. karstii* EGJMP15** | ***P. hymenocallidicola* EGJMP42** |
|---|---|---|---|
| Area %<br>45<br>40<br>35<br>30<br>25<br>20<br>15<br>10<br>5<br>0<br>C. gloeosporioides EGJMP3<br>C. karstii EGJMP15<br>P. hymenocallidicola EGJMP42 | **1FA**<br>**2FA**<br>**3FA**<br>**4FA**<br>**5FA**<br>**6FA**<br>**7FA**<br>**8FA**<br>**9FA**<br>**10FA**<br>**11FA**<br>**12FA** | **9FA**<br>**11FA**<br>**13FA**<br>**14FA**<br>**15FA**<br>**16FA**<br>**17FA**<br>**18FA** | **19FA**<br>**20FA**<br>**21FA** |

**1FA**: Dodecanoic acid; **2FA**: Tetradecanoic acid; **3FA**: 1-Nonadecene; **4FA**: Pentadecanoic acid, 14-methyl-, methyl ester; **5FA**: 2- Chloropropionic acid, hexadecyl ester; **6FA**: Heneicosane; **7FA**: Cyclotetracosane; **8FA**: Heptadecane, 2,6,10,15-tetramethyl; **9FA**: Hexadecane; **10FA**: Octacosane; **11FA**: Eicosane; **12FA**: Decanedioic acid, bis(2-ethylhexyl) ester; **13FA**: Undecane; **14FA**: Tetradecane; **15FA**: 2-Butenoic acid, 2-methyl-, methyl ester, (Z)-; **16FA**: Octadecane; **17FA**: Fumaric acid, ethyl 4-octyl ester; **18FA**: 5-Octenoic acid, 6-methyl; **19FA**: 1-Heptadecanol, acetate; **20FA**: Hexadecanoic acid, methyl ester; **21FA**: Octadecanoic acid, methyl ester

A total of 3 alkaloids (4.23%), 12 fatty acids (39.44%), 8 shikimates – phenylpropanoids (35.42%), 4 terpenoids (18.39%) and 4 unclassified (2.54%) metabolites were recognized from *C. gloeosporioides* EGJMP3. The major metabolites recognized in them includes Tetradecanoic acid [13FA] (fatty acid), 7,9-Di-tert-butyl-1-oxaspiro(4,5)deca-6,9-diene-2,8-dione [4T] (Terpenoids), 1,2-Benzenedicarboxylic acid, mono (2-ethylhexyl) ester [21SP], Diethyl Phthalate [3SP], and Dibutyl phthalate [6SP] (shikimates – phenylpropanoids). Similarly, 3 alkaloids (10.85%), 3 aminoacids-peptides (2.95%), 8 fatty acids (20.67%), 9 shikimates – phenylpropanoids (18.78%), 5 polyketides (8.57%), 5 terpenoids (11.52%) and 10 unclassified (26.64%) metabolites were recognized from *C. karstii* EGJMP15. 4,5,6-Pyrimidinetriamine [9UC], a nucleotide derivative, fatty acid derivatives such as Fumaric acid, ethyl 4-octyl ester [10FA] and 5-Octenoic acid, 6-methyl [11FA] (fatty acid), a shikimate – phenylpropanoids pathway metabolite Phenol, 2,4-bis(1,1-dimethylethyl)-[2SP], Quinoline, 6-methoxy [5A], an alkaloid were the prominently recognized metabolites from the extracts of *C. karstii* EGJMP15. Likewise, 3 alkaloids (2.97%), 2 aminoacids-peptides (5.36%), 3 fatty acids (7.45%), 13 shikimates – phenylpropanoids (60.76%), 4 polyketides (7.7%), 2 terpenoids (15.13%) and 1 unclassified (0.62%) metabolites were recognized from *P. hymenocallidicola* EGJMP42. The major metabolites observed in them were 1,2-Benzenedicarboxylic acid, di isooctyl ester [13SP], Dibutyl phthalate [6SP], Benzenemethanol,4-[(3,4-dihydroxy phenoxy)methyl]-3-hydroxy-[4SP], belonging to shikimates – phenylpropanoids pathways. S-Indacene, 1,2,3,5,6,7-hexahydro-1,1,5,5-tetramethyl-4,8-bis(3-methylbutyl)-[2T], a terpenoid and Hexadecanoic acid, methyl ester [2FA], a fatty acid were the other prominent metabolites recognized in *P. hymenocallidicola* EGJMP42.

## 4. Discussion

More than 70% of all small molecules approved as drugs are natural products, their derivatives or mimetics (Newman and Cragg, 2020). The inexhaustible source of novel chemotypes and pharmacophores in nature, evolving through complex and constant/transient interactions of diverse biota under variable abiotic conditions provides enormous prospects for new lead compounds discovery. Fungi have contributed to more than 38% of the bioactive metabolites (Avinash *et al.,* 2015). Endophytic fungi are increasingly recognized as sources of novel bioactive compounds and secondary metabolites for biological control (Priti *et al.,* 2009; Kusari and Spiteller 2011; Gouda *et al.,* 2016; Manganyi and Ateba, 2021). Biotechnological exploitations of endophytic fungi necessitate isolation, cultivation and bioprospecting of these organisms. The present study details the isolation, identification and bioprospecting of endophytic fungi from symptomless leaves of *Lantana camara, Mangifera indica* and *Manilkara zapota*. The host plants have horticultural and ethanobotanical significance. *Lantana camara* an aggressive wild weed, of late, has found horticultural significance as edge plants with tiny bunches of multi-colored flowers and emanate volatile compounds (Naik *et* al., 2008; Desire *et al*., 2019). *Mangifera indica* and *Manilkara zapota* are important cash crops, of high economical value. They are widely cultivated for their fruits and the perennial trees are easy to maintain. Pathogen diversity has been accounted erstwhile; however, endophytic fungi accounts are sparse (Trakunyingcharoen *et al*., 2013; Oza *et al.,* 2020). Documenting the endophytic fungal diversity in these plants provides a glimpse of total fungal diversity in the region and would also serve as a record of their host associations.

In this study, the fungal isolates were identified based on ITS sequences and ITS2 ribotyping. The utility of ITS markers as DNA barcodes in the correct identification of a broad range of fungi, with a most clearly defined barcode gap between inter- and intraspecific variations had been reported erstwhile (Schoch *et al*., 2012). ITS region of 33 morphotypes was sequenced and compared with the sequences of reference/ type materials available at NCBI database to ascertain their identity. Blast searches were restricted to sequence from type materials in most cases to avoid erroneous identification, which happens to be more prevalent in molecular identification methods (Nilsson *et al*., 2012; Raja *et al*., 2021). ITS2 ribotyping has been demonstrated to provide better phylogenetic assignments in several studies (Kruger and Gargas 2008; Ahvenniemi *et al.,* 2009; Padhi *et al.,* 2016). The observations of secondary structural features such as CBCs rendered further support to the clades formed in the phylogenetic trees generated based on ITS2 sequence – structure alignments.

The urgency for unravelling new antimicrobials has been raising drastically owing to the emergence and spread of resistance to the existing class of antimicrobials. ESKAPE organisms such as *E. faecium, S. aureus, K. pneumoniae, A. baumanii, P. aeruginosa,* and *Enterobacter* species have been reported as the main causative agents of nosocomial infections (Rice 2008). Also, *E. coli* and *S. typi* are the common pathogen of urinary and gastrointestinal tract. They have been widely reported with antimicrobial resistance. In several antimicrobial studies, test compounds against these organisms continues to be investigated (Mulani *et al.,* 2019; Pandey *et al*., 2021).

In the present study, DCM extract of *C. gloeosporioides*, *C. karstii* and *P. hymenocallidicola* culture filtrates, exhibited inhibitory effects against five test pathogens (*S. pneumonia*, *S. aureus*, *E. coli*, *K. pneumonia*, *S. typhi* A). The gram-positive pathogens were effectively inhibited at lower MIC values by the extracts of *C. karstii* and *P. hymenocallidicola* culture filtrates. Similar observation was previously reported for the ethyl acetate extract of *Curvularia lunata* tested against *S. aureus*, *E. coli*, *K. pneumonia*, *S. typhi*, and *X. campestris*. It effectively inhibited them at 1mg/mL, in the following order *S. aureus >S. typhi > E. coli* > *X. campestris* > *K. pneumonia* (Avinash *et al.,* 2015). Also, Synytsya *et al.,* (2017) reported that petroleum ether extract and aqueous extracts of several fungi manifested antibacterial activity against gram positive bacteria. Koohsari *et al.,* (2015) documented similar observation against several plant extracts. Likewise, the phthalate compounds extracted from *Brevibacterium mcbrellneri* effectively inhibited gram-positive bacteria at lower MIC values than the tested gram-positive bacteria (Rajamanickam *et al.,* 2017).

The GC-MS analysis revealed the presence of antimicrobial metabolites such as Diethyl Phthalate [2SP], Dibutyl phthalate [5SP], 1,2-Benzenedicarboxylic acid, mono (2-ethylhexyl) ester [6SP], 2,5-di-tert-Butyl-1,4-benzoquinone [2T], Pyrrolo[1,2-a]pyrazine-1,4-dione, hexahydro-3-(phenylmethyl)-[4AAP], and 2-Pyrrolidinone, 1-methyl-[2A]. Recently, Huang *et al*., (2021) summarized the antimicrobial and other biological activities exerted by phthalate esters and their derivatives. They have been documented to have broad spectrum antibacterial activity (Rajamanickam *et al.,* 2017). The antimicrobial activity of [2T] extracted from *Streptomyces* sp. VITVSK1 was demonstrated through both *in-vitro* and *in-sillico* methods (Gopal *et al.,* 2013; Jannu *et al*., 2015). Also, [4AAP] extracted from marine bacteria *Bacillus tequilensis* was demonstrated to exert antimicrobial activity against multidrug resistant *S. aureus* (Kiran *et al.,* 2018). Phaechamud *et al.,* (2012) reported the antimicrobial effect of [2A] against *S. aureus*, *E. coli* and *C. albicans*.

The GC-MS spectra also revealed the presence of several other metabolites widely associated with crude extracts of plant and microbial origins, exhibiting antimicrobial, antioxidant and anticancer activities. They include Thiazole, 5-methyl-[3A], Quinoline, 6-methoxy [5A], 1H-Indole, 5-methyl-2-phenyl-[8A], 1-Nonadecene [3FA], Heneicosane [6FA], Eicosane [11FA], Tetradecane [14FA], Octadecane [16FA], 7,9-Di-tert-butyl-1-oxaspiro(4,5)deca-6,9-diene-2,8-dione [1T], 2-Cyclohexen-1-one, 4-(1-methylethyl)-[8T]. The compound [3A] has been reported as the functional moiety of several thiazaole drugs and their derivatives with wide applications (Mohanty *et al.,* 2022). The metabolites such as [5A], [6A] and [9A] were belonging to quinoline based alkaloids, while several microbial and plant based quinoline and their derivatives have been reported with novel biological functions. The fatty acids and their hydrocarbon derivatives such as [3FA], [6FA], [11FA], [14FA], [16FA] and others listed in Table 8 had been erstwhile reported in the bioactive fractions of endophytic fungi like *Pestalotiopsis neglecta* BAB-5510 (Sharma *et al.,* 2016), *Chaetomium globosum* (Kaur *et al.,* 2020), *Trichoderma longibrachiatum* (Sarsaiya *et al.,* 2020), as well as plant extracts like *Terminalia travancorensis* (Lakshmi and Nair, 2017) and *Sterculia quadrifida* (Saragih and Siswadi 2019). They had been associated with antibacterial and antioxidant activities. The compound [1T] was found in DCM extracts of *C. gloeosporioides* and *C. karstii* culture filtrates. The same was reported from the extracts of *Plumeria pudicai* exerting antimicrobial activity. The essential oil from *Achillea santolina* flower, exhibiting antimicrobial activity contained 2-Cyclohexen-1-one, 4-(1-methylethyl)-(Dakah and Maarrouf, 2019) and the same [8T] was part of the DCM extract of *C. karstii* culture filtrate.

In addition, the antioxidant potentials documented for the fungal extracts in this study could be attributed to the total phenol and flavonoids content. They have been reported to possess a linear correlation with the antioxidant potentials (Yadav *et al.,* 2014; Hossain *et al.,* 2017; Aryal *et al.,* 2019). The structural features of most phenolics and flavonoids possess hydrogen donor adjacent to heteroatoms, which readily reacts to scavenge the free radicals (Moon and Shibamoto, 2009). The compounds such as Squalene [3T], Pyrrolo[1,2-a]pyrazine-1,4-dione, hexahydro-3-(2-methylpropyl)-[2AAP], 1-Nonadecene [3FA] and Hexadecanoic acid, methyl ester [20FA] documented in this study, had been erstwhile reported to possess antioxidant potentials (Ser *et al.,* 2015; Premathilaka and Silva, 2016; Kiran *et al.,* 2018; Lou-Bonafonte *et al.,* 2018). Several other quinones, phenolics and fatty acid compounds with redox potentials (listed in Table 5,7, and 8) could have also contributed to the antioxidant potential, nevertheless needs further confirmation.

Uzma et al., (2018) extensively reviewed the anticancer metabolites reported from endophytic fungi and underlines them to play a significant role in ensuring a constant supply of chemotherapeutics with high target specificity and minimal side effects at an affordable cost. Su *et al.,* (2014) reported *C. gloeosporioides* isolated from *Campotheca acuminata* to produce an anticancer metabolite campothecin in cultures. The culture filtrates of *Phyllosticta citricarpa, P. spinarum* and *P. melochiae* were reported to contain taxol, an anticancer metabolite (Kumaran *et al.,* 2008, Kumaran *et al.,* 2008a). Wijeratne *et al.,* (2008) reported the dose dependent cytotoxic and cell cycle arrest potential of tauranin, extracted from *P. spinarum* against PC-3M. The culture filtrates of three *Alternaria* spp. and one from *Preussia minima* exhibited cytotoxicity against leukemia (MOLT-4, PreB697) cell lines and lung cancer (A549) cell lines. Their cytotoxicity had been attributed to the presence of alternariol monomethyl ether and alternariol in the extracts (Zaferanloo *et al.,* 2018). In the present study, cytotoxicity effect of the DCM extracts of *C. gloeosporioides*, *C. karstii* and *P. hymenocallidicola* against PC3 cell lines were observed through the MTT assay and cell cycle analysis. The cytotoxicity manifested by the extracts could be attributed to their metabolite profile. Erstwhile, 1,2-Benzenedicarboxylic acid, mono (2-ethylhexyl) ester [6SP] (Krishnan *et al.,* 2014), 1,2-Benzenedicarboxylic acid, di isooctyl ester [23SP] (Rahman and Anwar 2006), Squalene [3T] (Lou-Bonafonte *et al.,* 2018), Thiazole, 5-methyl-[3A] (Borcea *et al.,* 2021; Mohanty *et al.,* 2022) were documented to exert cytotoxic potentials and the same were documented in the DCM extracts of *C. gloeosporioides*, *C. karstii* and *P. hymenocallidicola*. Further investigations of these isolates holds promise of potent lead molecules.

## 5. Conclusion

An exploration of endophytic fungi from leaves of three horticultural plants (*Lantana camara*, *Mangifera indica*, *Manilkara zapota*) resulted in 98 isolates which were shortlisted through the removal of isolates with redundant culture characteristics to 33 morphotypes. Thirty-three morphotypes were identified through Internal Transcribed Spacer (ITS) sequence and ITS2 ribotyping-based phylogenetic analyses. They were ascertained to be members of Ascomycota, representing 12 genera and 17 species. The Dicholoromethane (DCM) extracts of the *C. gloeosporioides* EGJMP3, *C. karstii* EGJMP15 and *P. hymenocallidicola* EGMP42) culture filtrates exhibited broad spectrum antibacterial potential, antioxidant potentials and cytotoxic potential against PC3 cell lines. GC-MS analyses of the DCM extracts of culture filtrates proved the presence of metabolites from alkaloids, terpene, Skimmate –Phenylpropanoid, fatty acids, polyketids pathways which could be attributed to the observed activity. Further characterization of the bioactive metabolites from these fungal isolates, could result in potential therapeutic molecules.

## CRediT authorship contribution statement

**Enthai Ganeshan Jagan:** Writing – review & editing, Writing - original draft, Visualization, Validation, Methodology, Investigation, Formal analysis, Data curation, Conceptualization. **Natesan Sundaresan:** Writing – review & editing, Investigation, Visualization, Validation, Formal analysis, Data curation. **Malathi Selvaraj:** Writing – review & editing, Validation, Data curation. **Pandy Rajapriya:** Writing – review & editing, Validation, Data curation. **Mohan Pandi:** Writing – review & editing, Supervision, Funding acquisition, Conceptualization.

