## SUPPLEMENTARY MATERIAL for "ITS2 ribotyping and bioprospecting of fungal endophytes from horticultural plants (*Lantana camara, Mangifera indica* and *Manilkara zapota*)"

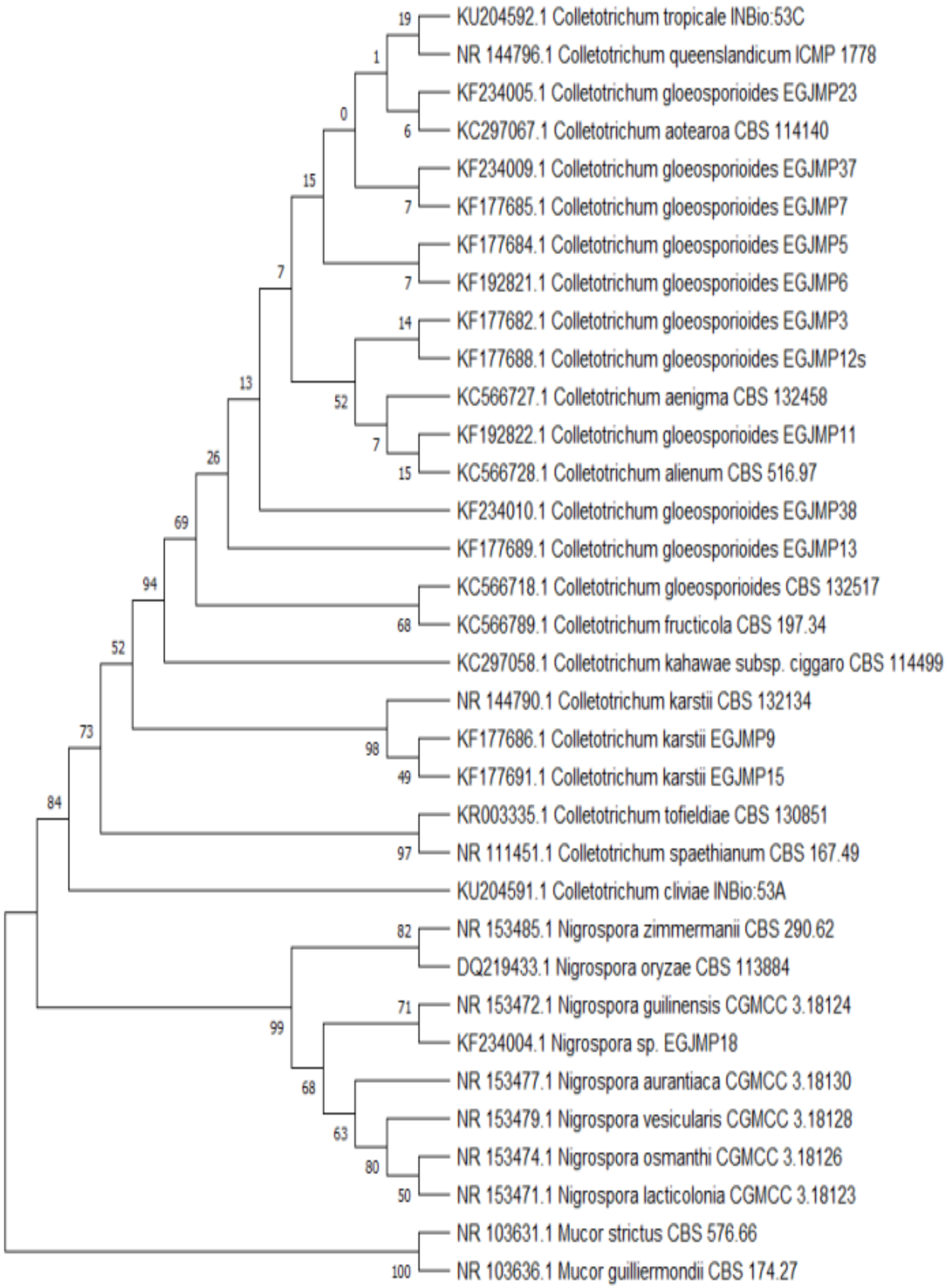



**Supplementary Fig. S1.** Maximum likelihood phylogenetic tree generated based on ITS sequence using Mega X, with 1000 bootstrap iteration for the two Sorodariomycetes genera namely *Colletotrichum* and *Nigrospora*. Sequences of *Mucor* belonging to Zygomycetes were used as outgroup.

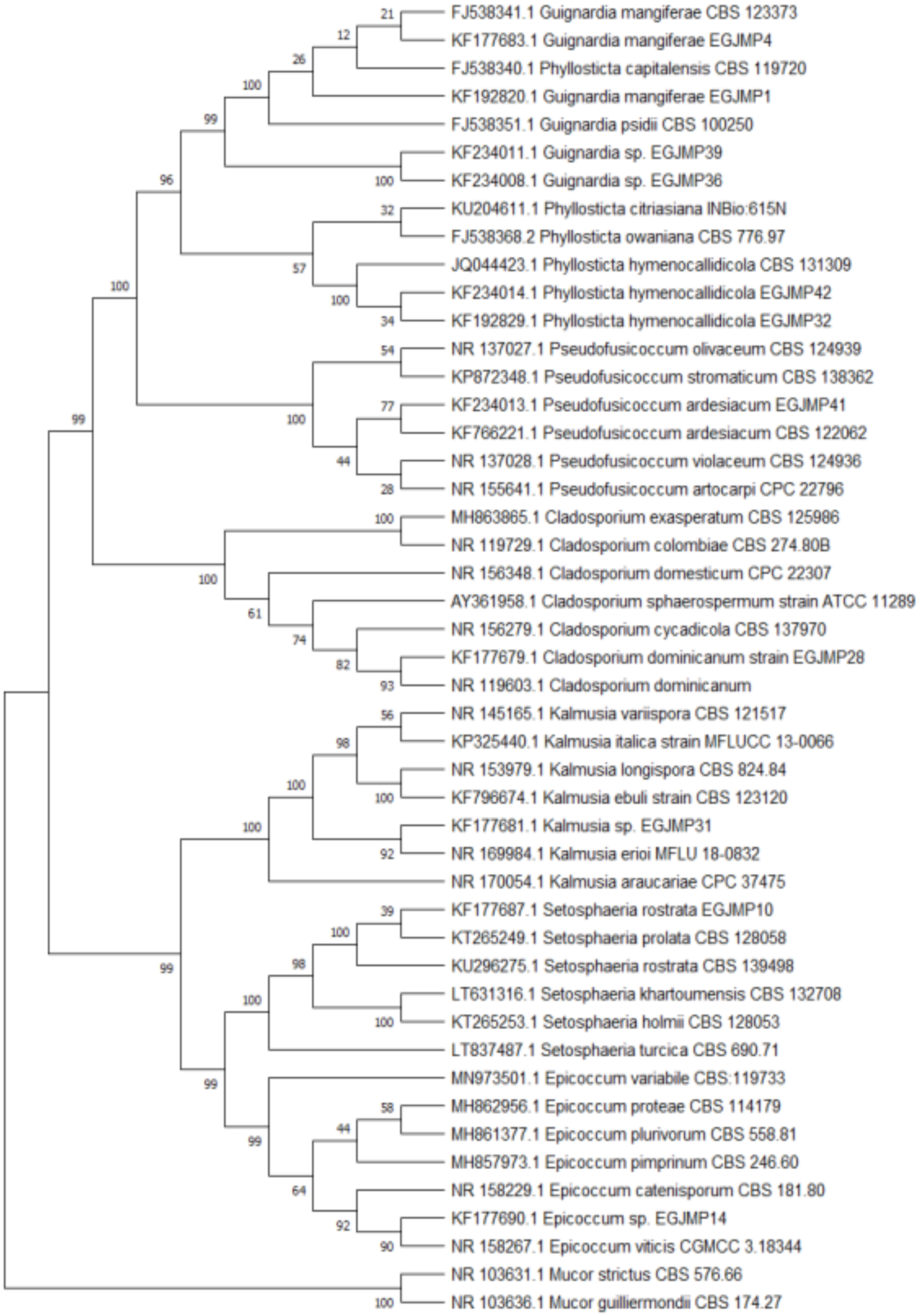


**Supplementary Fig. S2.** Maximum likelihood phylogenetic tree generated based on ITS sequence using Mega X, with 1000 bootstrap iteration for the Sorodariomycetes genera belonging to Xylariaceae family, namely Daldinia, Xylaria, Hypoxylon and Biscogniauxia. Sequences of *Mucor* belonging to Zygomycetes were used as outgroup.

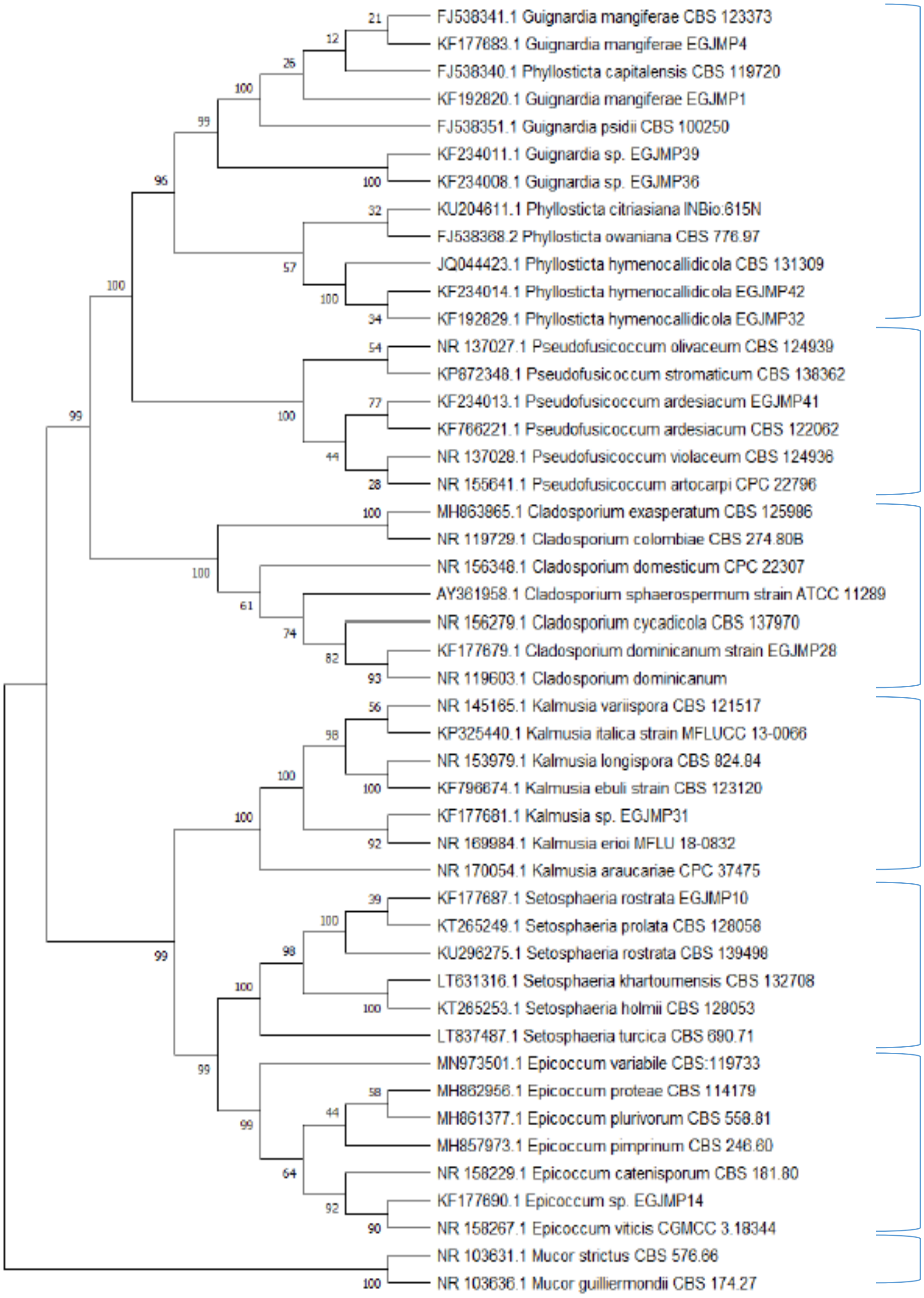


**Supplementary Fig. S3.** Maximum likelihood phylogram generated based on ITS sequence using Mega X, with 1000 bootstrap iteration for the six Dothideomycetes genera namely *Epicoccum* (Didymellaceae), *Setosphaeria* (Pleosporaceae), *Kalmusia* (Montagnulaceae), *Cladosporium* (Cladosporiacae), *Pseudofusicoccum* (Botryosphaeriaceae) and *Phyllosticta/Guignardia* (Phyllostictaceae). Sequences of Mucor belonging to Zygomycetes were used as outgroup.

**Supplementary Table S1.** CBCs observed among the ITS2 secondary structures of *Colletotrichum* and *Nigrospora*

| | Organism | 01 | 02 | 03 | 04 | 05 | 06 | 07 | 08 | 09 | 10 | 11 | 12 | 13 | 14 | 15 | 16 | 17 | 18 | 19 | 20 | 21 | 22 | 23 | 24 | 25 | 26 | 27 | 28 | 29 | 30 | 31 | 32 | 33 | 34 |
|---|---|---|---|---|---|---|---|---|---|---|---|---|---|---|---|---|---|---|---|---|---|---|---|---|---|---|---|---|---|---|---|---|---|---|---|
| 01 | NR_144790.1_Colletotrichum_karstii_CBS_132134 | 0 | | | | | | | | | | | | | | | | | | | | | | | | | | | | | | | | | |
| 02 | NR_111451.1_Colletotrichum_spaethianum_CBS_167.49 | 0 | 0 | | | | | | | | | | | | | | | | | | | | | | | | | | | | | | | | |
| 03 | KF177689.1_Colletotrichum_gloeosporioides_EGJMP13 | 1 | 1 | 0 | | | | | | | | | | | | | | | | | | | | | | | | | | | | | | | |
| 04 | KF177688.1_Colletotrichum_gloeosporioides_EGJMP12 | 1 | 1 | 0 | 0 | | | | | | | | | | | | | | | | | | | | | | | | | | | | | | |
| 05 | KF177691.1_Colletotrichum_karstii_EGJMP15 | 0 | 0 | 1 | 1 | 0 | | | | | | | | | | | | | | | | | | | | | | | | | | | | | |
| 06 | KF192821.1_Colletotrichum_gloeosporioides_EGJMP6 | 1 | 1 | 0 | 0 | 1 | 0 | | | | | | | | | | | | | | | | | | | | | | | | | | | | |
| 07 | KF192822.1_Colletotrichum_gloeosporioides_EGJMP11 | 1 | 1 | 0 | 0 | 1 | 0 | 0 | | | | | | | | | | | | | | | | | | | | | | | | | | | |
| 08 | KC566718.1_Colletotrichum_gloeosporioides_CBS_132517 | 1 | 1 | 0 | 0 | 1 | 0 | 0 | 0 | | | | | | | | | | | | | | | | | | | | | | | | | | |
| 09 | KC297058.1_Colletotrichum_kahawae_subsp._ciggaro_CBS_114499 | 0 | 0 | 1 | 1 | 0 | 1 | 1 | 1 | 0 | | | | | | | | | | | | | | | | | | | | | | | | | |
| 10 | KC297067.1_Colletotrichum_aotearoa_CBS_114140 | 1 | 1 | 0 | 0 | 1 | 0 | 0 | 0 | 1 | 0 | | | | | | | | | | | | | | | | | | | | | | | | |
| 11 | KC566727.1_Colletotrichum_aenigma_CBS_132458 | 1 | 1 | 0 | 0 | 1 | 0 | 0 | 0 | 1 | 0 | 0 | | | | | | | | | | | | | | | | | | | | | | | |
| 12 | NR_144796.1_Colletotrichum_queenslandicum_ICMP_1778 | 1 | 1 | 0 | 0 | 1 | 0 | 0 | 0 | 1 | 0 | 0 | 0 | | | | | | | | | | | | | | | | | | | | | | |
| 13 | KU204591.1_Colletotrichum_cliviae_INBio:53A | 0 | 0 | 1 | 1 | 0 | 1 | 1 | 1 | 0 | 1 | 1 | 1 | 0 | | | | | | | | | | | | | | | | | | | | | |
| 14 | KU204592.1_Colletotrichum_tropicale_INBio:53C | 1 | 1 | 0 | 0 | 1 | 0 | 0 | 0 | 1 | 0 | 0 | 0 | 1 | 0 | | | | | | | | | | | | | | | | | | | | |
| 15 | KR003335.1_Colletotrichum_tofieldiae_CBS_130851 | 0 | 0 | 1 | 1 | 0 | 1 | 1 | 1 | 0 | 1 | 1 | 1 | 0 | 1 | 0 | | | | | | | | | | | | | | | | | | | |
| 16 | KF234005.1_Colletotrichum_gloeosporioides_EGJMP23 | 1 | 1 | 0 | 0 | 1 | 0 | 0 | 0 | 1 | 0 | 0 | 0 | 1 | 0 | 1 | 0 | | | | | | | | | | | | | | | | | | |
| 17 | KF234010.1_Colletotrichum_gloeosporioides_EGJMP38 | 1 | 1 | 0 | 0 | 1 | 0 | 0 | 0 | 1 | 0 | 0 | 0 | 1 | 0 | 1 | 0 | 0 | | | | | | | | | | | | | | | | | |
| 18 | KF234009.1_Colletotrichum_gloeosporioides_EGJMP37 | 1 | 1 | 0 | 0 | 1 | 0 | 0 | 0 | 1 | 0 | 0 | 0 | 1 | 0 | 1 | 0 | 0 | 0 | | | | | | | | | | | | | | | | |
| 19 | KF177684.1_Colletotrichum_gloeosporioides_EGJMP5 | 1 | 1 | 0 | 0 | 1 | 0 | 0 | 0 | 1 | 0 | 0 | 0 | 1 | 0 | 1 | 0 | 0 | 0 | 0 | | | | | | | | | | | | | | | |
| 20 | KF177685.1_Colletotrichum_gloeosporioides_EGJMP7 | 1 | 1 | 0 | 0 | 1 | 0 | 0 | 0 | 1 | 0 | 0 | 0 | 1 | 0 | 1 | 0 | 0 | 0 | 0 | 0 | | | | | | | | | | | | | | |
| 21 | KF177686.1_Colletotrichum_karstii_EGJMP9 | 0 | 0 | 1 | 1 | 0 | 1 | 1 | 1 | 0 | 1 | 1 | 1 | 0 | 1 | 0 | 1 | 1 | 1 | 1 | 1 | 0 | | | | | | | | | | | | | |
| 22 | KF177682.1_Colletotrichum_gloeosporioides_EGJMP3 | 1 | 1 | 0 | 0 | 1 | 0 | 0 | 0 | 1 | 0 | 0 | 0 | 1 | 0 | 1 | 0 | 0 | 0 | 0 | 0 | 1 | 0 | | | | | | | | | | | | |
| 23 | KC566789.1_Colletotrichum_fructicola_CBS_197.34 | 1 | 1 | 0 | 0 | 1 | 0 | 0 | 0 | 1 | 0 | 0 | 0 | 1 | 0 | 1 | 0 | 0 | 0 | 0 | 0 | 1 | 0 | 0 | | | | | | | | | | | |
| 24 | KC566728.1_Colletotrichum_alienum_CBS_516.97 | 1 | 1 | 0 | 0 | 1 | 0 | 0 | 0 | 1 | 0 | 0 | 0 | 1 | 0 | 1 | 0 | 0 | 0 | 0 | 0 | 1 | 0 | 0 | 0 | | | | | | | | | | |
| 25 | NR_153485.1_Nigrospora_zimmermanii_CBS_290.62 | 1 | 1 | 1 | 1 | 1 | 1 | 1 | 1 | 1 | 1 | 1 | 1 | 1 | 1 | 1 | 1 | 1 | 1 | 1 | 1 | 1 | 1 | 1 | 1 | 0 | | | | | | | | | |
| 26 | NR_153479.1_Nigrospora_vesicularis_CGMCC_3.18128 | 1 | 1 | 1 | 1 | 1 | 1 | 1 | 1 | 1 | 1 | 1 | 1 | 1 | 1 | 1 | 1 | 1 | 1 | 1 | 1 | 1 | 1 | 1 | 1 | 1 | 0 | | | | | | | | |
| 27 | NR_153477.1_Nigrospora_aurantiaca_CGMCC_3.18130 | 1 | 1 | 1 | 1 | 1 | 1 | 1 | 1 | 1 | 1 | 1 | 1 | 1 | 1 | 1 | 1 | 1 | 1 | 1 | 1 | 1 | 1 | 1 | 1 | 1 | 0 | 0 | | | | | | | |
| 28 | NR_153474.1_Nigrospora_osmanthi_CGMCC_3.18126 | 1 | 1 | 1 | 1 | 1 | 1 | 1 | 1 | 1 | 1 | 1 | 1 | 1 | 1 | 1 | 1 | 1 | 1 | 1 | 1 | 1 | 1 | 1 | 1 | 1 | 0 | 1 | 0 | | | | | | |
| 29 | NR_153472.1_Nigrospora_guilinensis_CGMCC_3.18124 | 1 | 1 | 1 | 1 | 1 | 1 | 1 | 1 | 1 | 1 | 1 | 1 | 1 | 1 | 1 | 1 | 1 | 1 | 1 | 1 | 1 | 1 | 1 | 1 | 1 | 0 | 0 | 1 | 0 | | | | | |
| 30 | NR_153471.1_Nigrospora_lacticolonia_CGMCC_3.18123 | 1 | 1 | 1 | 1 | 1 | 1 | 1 | 1 | 1 | 1 | 1 | 1 | 1 | 1 | 1 | 1 | 1 | 1 | 1 | 1 | 1 | 1 | 1 | 1 | 1 | 0 | 1 | 0 | 1 | 0 | | | | |
| 31 | DQ219433.1_Nigrospora_oryzae_CBS_113884 | 1 | 1 | 1 | 1 | 1 | 1 | 1 | 1 | 1 | 1 | 1 | 1 | 1 | 1 | 1 | 1 | 1 | 1 | 1 | 1 | 1 | 1 | 1 | 1 | 0 | 1 | 1 | 2 | 1 | 2 | 0 | | | |
| 32 | KF234004.1_Nigrospora_sp._EGJMP18 | 1 | 1 | 1 | 1 | 1 | 1 | 1 | 1 | 1 | 1 | 1 | 1 | 1 | 1 | 1 | 1 | 1 | 1 | 1 | 1 | 1 | 1 | 1 | 1 | 1 | 0 | 0 | 0 | 0 | 0 | 1 | 0 | | |
| 33 | NR_103631.1_Mucor_strictus_CBS_576.66 | 4 | 4 | 4 | 4 | 4 | 4 | 4 | 4 | 4 | 4 | 4 | 4 | 4 | 4 | 4 | 4 | 4 | 4 | 4 | 4 | 4 | 4 | 4 | 4 | 5 | 5 | 5 | 4 | 5 | 4 | 5 | 5 | 0 | |
| 34 | NR_103636.1_Mucor_guilliermondii_CBS_174.27 | 5 | 5 | 5 | 5 | 5 | 5 | 5 | 5 | 5 | 5 | 5 | 5 | 5 | 5 | 5 | 5 | 5 | 5 | 5 | 5 | 5 | 5 | 5 | 5 | 6 | 6 | 6 | 5 | 6 | 5 | 6 | 6 | 3 | 0 |

**Supplementary Table S2.** CBCs observed among the ITS2 secondary structures of *Daldinia, Xylaria, Hypoxylon and Biscogniauxia.*

| | Organism | 01 | 02 | 03 | 04 | 05 | 06 | 07 | 08 | 09 | 10 | 11 | 12 | 13 | 14 | 15 | 16 | 17 | 18 | 19 | 20 | 21 | 22 | 23 | 24 | 25 | 26 | 27 | 28 | 29 | 30 | 31 | 32 | 33 | 34 | 35 |
|---|---|---|---|---|---|---|---|---|---|---|---|---|---|---|---|---|---|---|---|---|---|---|---|---|---|---|---|---|---|---|---|---|---|---|---|---|
| 01 | JX658477.1_Daldinia_dennisii_CBS_114741 | 0 | | | | | | | | | | | | | | | | | | | | | | | | | | | | | | | | | | |
| 02 | JX658436.1_Daldinia_bambusicola_CBS_122872 | 2 | 0 | | | | | | | | | | | | | | | | | | | | | | | | | | | | | | | | | |
| 03 | JX658463.1_Daldinia_childiae_CBS_116987 | 0 | 1 | 0 | | | | | | | | | | | | | | | | | | | | | | | | | | | | | | | | |
| 04 | NR_152501.1_Daldinia_vernicosa_CBS_119316 | 0 | 1 | 0 | 0 | | | | | | | | | | | | | | | | | | | | | | | | | | | | | | | |
| 05 | KF192826.1_Daldinia_eschscholtzii_EGJMP21 | 3 | 0 | 1 | 2 | 0 | | | | | | | | | | | | | | | | | | | | | | | | | | | | | | |
| 06 | KF234006.1_Daldinia_eschscholtzii_EGJMP26 | 3 | 0 | 1 | 2 | 0 | 0 | | | | | | | | | | | | | | | | | | | | | | | | | | | | | |
| 07 | AM749933.1_Daldinia_caldariorum_ATCC_36660 | 2 | 0 | 1 | 1 | 0 | 0 | 0 | | | | | | | | | | | | | | | | | | | | | | | | | | | | |
| 08 | JX658438.1_Daldinia_eschscholtzii_CBS_122876 | 3 | 0 | 1 | 2 | 0 | 0 | 0 | 0 | | | | | | | | | | | | | | | | | | | | | | | | | | | |
| 09 | KU683752.1_Biscogniauxia_nummularia_CBS_969.70 | 5 | 4 | 4 | 3 | 6 | 6 | 4 | 6 | 0 | | | | | | | | | | | | | | | | | | | | | | | | | | |
| 10 | KU684016.1_Biscogniauxia_marginata_CBS_124505 | 5 | 5 | 4 | 4 | 5 | 5 | 5 | 5 | 3 | 0 | | | | | | | | | | | | | | | | | | | | | | | | | |
| 11 | JF295129.1_Biscogniauxia_mediterranea_CPC:18217 | 4 | 4 | 4 | 2 | 6 | 6 | 4 | 6 | 3 | 4 | 0 | | | | | | | | | | | | | | | | | | | | | | | | |
| 12 | KY250378.1_Biscogniauxia_aff._uniapiculata_GAB220 | 5 | 5 | 6 | 3 | 6 | 6 | 5 | 6 | 4 | 4 | 0 | 0 | | | | | | | | | | | | | | | | | | | | | | | |
| 13 | EF026132.1_Biscogniauxia_anceps_123 | 5 | 4 | 4 | 3 | 7 | 7 | 4 | 7 | 2 | 3 | 1 | 1 | 0 | | | | | | | | | | | | | | | | | | | | | | |
| 14 | KF192824.1_Biscogniauxia_sp._EGJMP19 | 4 | 4 | 4 | 3 | 6 | 6 | 4 | 6 | 2 | 3 | 1 | 1 | 0 | 0 | | | | | | | | | | | | | | | | | | | | | |
| 15 | EF026150.1_Biscogniauxia_arima_122 | 2 | 3 | 3 | 1 | 4 | 4 | 3 | 4 | 3 | 3 | 3 | 3 | 3 | 3 | 0 | | | | | | | | | | | | | | | | | | | | |
| 16 | KF177678.1_Hypoxylon_sp._EGJMP27 | 2 | 2 | 2 | 2 | 3 | 3 | 2 | 3 | 5 | 6 | 5 | 6 | 5 | 6 | 3 | 0 | | | | | | | | | | | | | | | | | | | |
| 17 | KF192825.1_Hypoxylon_anthochroum_EGJMP20 | 0 | 2 | 1 | 0 | 3 | 3 | 2 | 3 | 6 | 5 | 4 | 5 | 6 | 6 | 3 | 3 | 0 | | | | | | | | | | | | | | | | | | |
| 18 | NR_155185.1_Hypoxylon_petriniae_CBS_114746 | 2 | 2 | 2 | 1 | 4 | 4 | 2 | 4 | 3 | 5 | 3 | 3 | 3 | 3 | 2 | 1 | 1 | 0 | | | | | | | | | | | | | | | | | |
| 19 | NR_155155.1_Hypoxylon_addis_MUCL_52797 | 3 | 3 | 1 | 2 | 5 | 5 | 4 | 5 | 4 | 5 | 5 | 4 | 4 | 4 | 2 | 1 | 2 | 2 | 0 | | | | | | | | | | | | | | | | |
| 20 | KC968930.1_Hypoxylon_gibriacense_MUCL:52698 | 2 | 2 | 1 | 2 | 3 | 3 | 2 | 3 | 5 | 6 | 5 | 5 | 4 | 5 | 4 | 0 | 3 | 1 | 1 | 0 | | | | | | | | | | | | | | | |
| 21 | JQ009306.1_Hypoxylon_perforatum_YMJ_5_(JDR) | 2 | 2 | 2 | 2 | 2 | 2 | 3 | 2 | 4 | 4 | 3 | 3 | 3 | 3 | 2 | 1 | 1 | 1 | 1 | 1 | 0 | | | | | | | | | | | | | | |
| 22 | JN660819.1_Hypoxylon_anthochroum_9_(JDR) | 0 | 2 | 1 | 0 | 3 | 3 | 2 | 3 | 6 | 5 | 4 | 5 | 6 | 6 | 3 | 3 | 0 | 1 | 2 | 3 | 1 | 0 | | | | | | | | | | | | | |
| 23 | JN660823.1_Hypoxylon_cercidicola_315_(JDR) | 1 | 2 | 1 | 1 | 3 | 3 | 2 | 3 | 3 | 5 | 4 | 4 | 3 | 3 | 2 | 1 | 2 | 0 | 2 | 1 | 1 | 2 | 0 | | | | | | | | | | | | |
| 24 | KF177680.1_Xylaria_feejeensis_EGJMP30 | 0 | 2 | 0 | 0 | 1 | 1 | 2 | 1 | 3 | 4 | 4 | 4 | 3 | 3 | 2 | 0 | 1 | 1 | 3 | 0 | 2 | 1 | 0 | 0 | | | | | | | | | | | |
| 25 | KF177677.1_Xylaria_feejeensis_EGJMP25 | 0 | 2 | 0 | 0 | 1 | 1 | 2 | 1 | 3 | 4 | 4 | 4 | 3 | 3 | 2 | 0 | 1 | 1 | 3 | 0 | 2 | 1 | 0 | 0 | 0 | | | | | | | | | | |
| 26 | KF192828.1_Xylaria_psidii_EGJMP24 | 1 | 2 | 1 | 1 | 2 | 2 | 2 | 2 | 4 | 5 | 4 | 4 | 3 | 3 | 2 | 1 | 3 | 0 | 2 | 0 | 2 | 3 | 0 | 1 | 1 | 0 | | | | | | | | | |
| 27 | KF192827.1_Xylaria_feejeensis_EGJMP22 | 0 | 2 | 0 | 0 | 1 | 1 | 2 | 1 | 3 | 4 | 4 | 4 | 3 | 3 | 2 | 0 | 1 | 1 | 3 | 0 | 2 | 1 | 0 | 0 | 0 | 1 | 0 | | | | | | | | |
| 28 | KR348864.1_Xylaria_feejeensis_UOC_MINNP_MK34 | 2 | 2 | 2 | 2 | 3 | 3 | 3 | 3 | 5 | 6 | 5 | 5 | 4 | 4 | 2 | 2 | 3 | 2 | 2 | 1 | 3 | 3 | 1 | 0 | 0 | 2 | 0 | 0 | | | | | | | |
| 29 | DQ322158.1_Xylaria_psidii_SUT124 | 1 | 2 | 1 | 1 | 2 | 2 | 2 | 2 | 4 | 5 | 4 | 4 | 3 | 3 | 2 | 1 | 3 | 0 | 2 | 0 | 2 | 3 | 0 | 1 | 1 | 0 | 1 | 2 | 0 | | | | | | |
| 30 | AF163027.1_Xylaria_apiculata_CBS_365.81 | 1 | 3 | 1 | 1 | 2 | 2 | 3 | 2 | 3 | 4 | 3 | 3 | 2 | 2 | 2 | 1 | 2 | 0 | 3 | 1 | 3 | 2 | 0 | 2 | 2 | 0 | 2 | 3 | 0 | 0 | | | | | |
| 31 | MH211700.1_Xylaria_poitei_FLAS-F-61029 | 1 | 1 | 2 | 1 | 3 | 3 | 1 | 3 | 4 | 5 | 4 | 4 | 3 | 4 | 2 | 1 | 2 | 0 | 2 | 0 | 1 | 2 | 0 | 1 | 1 | 1 | 1 | 1 | 1 | 1 | 0 | | | | |
| 32 | AF163028.1_Xylaria_arbuscula_CBS_454.63 | 1 | 1 | 1 | 1 | 2 | 2 | 1 | 2 | 4 | 5 | 3 | 3 | 3 | 3 | 2 | 1 | 2 | 0 | 1 | 0 | 1 | 2 | 0 | 0 | 0 | 0 | 0 | 1 | 0 | 0 | 2 | 0 | | | |
| 33 | AF163040.1_Xylaria_mali_CBS_385.35 | 1 | 2 | 1 | 1 | 2 | 2 | 2 | 2 | 5 | 6 | 4 | 4 | 4 | 3 | 2 | 1 | 2 | 0 | 3 | 0 | 2 | 2 | 0 | 2 | 2 | 2 | 2 | 3 | 2 | 2 | 2 | 1 | 0 | | |
| 34 | NR_103631.1_Mucor_strictus_CBS_576.66 | 3 | 4 | 4 | 4 | 4 | 4 | 3 | 4 | 2 | 2 | 3 | 3 | 3 | 3 | 4 | 3 | 4 | 3 | 3 | 4 | 4 | 4 | 3 | 5 | 5 | 5 | 5 | 5 | 5 | 5 | 3 | 4 | 5 | 0 | |
| 35 | NR_103636.1_Mucor_guilliermondii_CBS_174.27 | 5 | 6 | 5 | 6 | 9 | 9 | 6 | 9 | 7 | 6 | 7 | 6 | 7 | 7 | 8 | 7 | 8 | 7 | 6 | 8 | 4 | 8 | 7 | 8 | 8 | 10 | 8 | 8 | 10 | 9 | 8 | 9 | 9 | 3 | 0 |

**Supplementary Table S3.** CBCs observed among the ITS2 secondary structures of *Epicoccum*, *Setosphaeria*, *Kalmusia*, *Cladosporium*, *Pseudofusicoccum* and *Phyllosticta/ Guignardia*.

| | Organism | 01 | 02 | 03 | 04 | 05 | 06 | 07 | 08 | 09 | 10 | 11 | 12 | 13 | 14 | 15 | 16 | 17 | 18 | 19 | 20 | 21 | 22 | 23 | 24 | 25 | 26 | 27 | 28 | 29 | 30 | 31 | 32 | 33 | 34 | 35 | 36 | 37 | 38 | 39 | 40 | 41 | 42 | 43 | 44 | 45 | 46 | 47 |
|---|---|---|---|---|---|---|---|---|---|---|---|---|---|---|---|---|---|---|---|---|---|---|---|---|---|---|---|---|---|---|---|---|---|---|---|---|---|---|---|---|---|---|---|---|---|---|---|---|
| 01 | FJ538340.1_Phyllosticta_capitalensis_CBS_119720 | 0 | | | | | | | | | | | | | | | | | | | | | | | | | | | | | | | | | | | | | | | | | | | | | | |
| 02 | FJ538341.1_Guignardia_mangiferae_CBS_123373 | 0 | 0 | | | | | | | | | | | | | | | | | | | | | | | | | | | | | | | | | | | | | | | | | | | | | |
| 03 | KF177683.1_Guignardia_mangiferae_EGJMP4 | 0 | 0 | 0 | | | | | | | | | | | | | | | | | | | | | | | | | | | | | | | | | | | | | | | | | | | | |
| 04 | KF234011.1_Guignardia_sp._EGJMP39 | 1 | 1 | 1 | 0 | | | | | | | | | | | | | | | | | | | | | | | | | | | | | | | | | | | | | | | | | | | |
| 05 | KF234008.1_Guignardia_sp._EGJMP36 | 1 | 1 | 1 | 0 | 0 | | | | | | | | | | | | | | | | | | | | | | | | | | | | | | | | | | | | | | | | | | |
| 06 | FJ538368.2_Phyllosticta_owaniana_CBS_776.97 | 1 | 1 | 1 | 0 | 0 | 0 | | | | | | | | | | | | | | | | | | | | | | | | | | | | | | | | | | | | | | | | | |
| 07 | KF192820.1_Guignardia_mangiferae_EGJMP1 | 0 | 0 | 0 | 1 | 1 | 1 | 0 | | | | | | | | | | | | | | | | | | | | | | | | | | | | | | | | | | | | | | | | |
| 08 | KF234014.1_Phyllosticta_hymenocallidicola_EGJMP42 | 1 | 1 | 1 | 0 | 0 | 0 | 1 | 0 | | | | | | | | | | | | | | | | | | | | | | | | | | | | | | | | | | | | | | | |
| 09 | KF192829.1_Phyllosticta_hymenocallidicola_EGJMP32 | 1 | 1 | 1 | 0 | 0 | 0 | 1 | 0 | 0 | | | | | | | | | | | | | | | | | | | | | | | | | | | | | | | | | | | | | | |
| 10 | JQ044423.1_Phyllosticta_hymenocallidicola_CBS_131309 | 1 | 1 | 1 | 0 | 0 | 0 | 1 | 0 | 0 | 0 | | | | | | | | | | | | | | | | | | | | | | | | | | | | | | | | | | | | | |
| 11 | KU204611.1_Phyllosticta_citriasiana_INBio:615N | 1 | 1 | 1 | 0 | 0 | 0 | 1 | 0 | 0 | 0 | 0 | | | | | | | | | | | | | | | | | | | | | | | | | | | | | | | | | | | | |
| 12 | FJ538351.1_Guignardia_psidii_CBS_100250 | 0 | 0 | 0 | 1 | 1 | 1 | 0 | 1 | 1 | 1 | 1 | 0 | | | | | | | | | | | | | | | | | | | | | | | | | | | | | | | | | | | |
| 13 | NR_119603.1_Cladosporium_dominicanum | 3 | 3 | 3 | 2 | 2 | 2 | 3 | 2 | 2 | 2 | 2 | 3 | 0 | | | | | | | | | | | | | | | | | | | | | | | | | | | | | | | | | | |
| 14 | MH863865.1_Cladosporium_exasperatum_CBS_125986 | 2 | 2 | 2 | 3 | 3 | 3 | 2 | 3 | 3 | 3 | 3 | 2 | 1 | 0 | | | | | | | | | | | | | | | | | | | | | | | | | | | | | | | | | |
| 15 | NR_156279.1_Cladosporium_cycadicola_CBS_137970 | 3 | 3 | 3 | 2 | 2 | 2 | 3 | 2 | 2 | 2 | 2 | 3 | 0 | 1 | 0 | | | | | | | | | | | | | | | | | | | | | | | | | | | | | | | | |
| 16 | NR_156348.1_Cladosporium_domesticum_CPC_22307 | 3 | 3 | 3 | 2 | 2 | 2 | 3 | 2 | 2 | 2 | 2 | 3 | 0 | 1 | 0 | 0 | | | | | | | | | | | | | | | | | | | | | | | | | | | | | | | |
| 17 | AY361958.1_Cladosporium_sphaerospermum_ATCC_11289 | 3 | 3 | 3 | 2 | 2 | 2 | 3 | 2 | 2 | 2 | 2 | 3 | 0 | 1 | 0 | 0 | 0 | | | | | | | | | | | | | | | | | | | | | | | | | | | | | | |
| 18 | KF177679.1_Cladosporium_dominicanum_EGJMP28 | 3 | 3 | 3 | 2 | 2 | 2 | 3 | 2 | 2 | 2 | 2 | 3 | 0 | 1 | 0 | 0 | 0 | 0 | | | | | | | | | | | | | | | | | | | | | | | | | | | | | |
| 19 | NR_119729.1_Cladosporium_colombiae_CBS_274.80B | 2 | 2 | 2 | 3 | 3 | 3 | 2 | 3 | 3 | 3 | 3 | 2 | 1 | 0 | 1 | 1 | 1 | 1 | 0 | | | | | | | | | | | | | | | | | | | | | | | | | | | | |
| 20 | LT837487.1_Setosphaeria_turcica_CBS_690.71 | 2 | 2 | 2 | 0 | 1 | 1 | 2 | 1 | 1 | 1 | 2 | 2 | 1 | 2 | 1 | 1 | 1 | 1 | 2 | 0 | | | | | | | | | | | | | | | | | | | | | | | | | | | |
| 21 | KT265249.1_Setosphaeria_prolata_CBS_128058 | 2 | 2 | 2 | 0 | 1 | 1 | 2 | 1 | 1 | 1 | 2 | 2 | 1 | 2 | 1 | 1 | 1 | 1 | 2 | 2 | 0 | | | | | | | | | | | | | | | | | | | | | | | | | | |
| 22 | KT265253.1_Setosphaeria_holmii_CBS_128053 | 2 | 2 | 2 | 0 | 1 | 1 | 2 | 1 | 1 | 1 | 2 | 2 | 1 | 2 | 1 | 1 | 1 | 1 | 2 | 2 | 0 | 0 | | | | | | | | | | | | | | | | | | | | | | | | | |
| 23 | KU296275.1_Setosphaeria_rostrata_CBS_139498 | 2 | 2 | 2 | 0 | 1 | 1 | 2 | 1 | 1 | 1 | 2 | 2 | 1 | 2 | 1 | 1 | 1 | 1 | 2 | 2 | 0 | 0 | 0 | | | | | | | | | | | | | | | | | | | | | | | | |
| 24 | KF177687.1_Setosphaeria_rostrata_EGJMP10 | 2 | 2 | 2 | 0 | 1 | 1 | 2 | 1 | 1 | 1 | 2 | 2 | 1 | 2 | 1 | 1 | 1 | 1 | 2 | 2 | 0 | 0 | 0 | 0 | | | | | | | | | | | | | | | | | | | | | | | |
| 25 | LT631316.1_Setosphaeria_khartoumensis_CBS_132708 | 2 | 2 | 2 | 0 | 1 | 1 | 2 | 1 | 1 | 1 | 2 | 2 | 1 | 2 | 1 | 1 | 1 | 1 | 2 | 2 | 0 | 0 | 0 | 0 | 0 | | | | | | | | | | | | | | | | | | | | | | |
| 26 | KF234013.1_Pseudofusicoccum_ardesiacum_EGJMP41 | 1 | 1 | 1 | 0 | 0 | 1 | 1 | 0 | 0 | 0 | 0 | 1 | 2 | 3 | 2 | 2 | 2 | 2 | 3 | 2 | 1 | 1 | 1 | 1 | 1 | 0 | | | | | | | | | | | | | | | | | | | | | |
| 27 | KF766221.1_Pseudofusicoccum_ardesiacum_CBS_122062 | 1 | 1 | 1 | 0 | 0 | 1 | 1 | 0 | 0 | 0 | 0 | 1 | 2 | 3 | 2 | 2 | 2 | 2 | 3 | 2 | 1 | 1 | 1 | 1 | 1 | 0 | 0 | | | | | | | | | | | | | | | | | | | | |
| 28 | NR_137028.1_Pseudofusicoccum_violaceum_CBS_124936 | 1 | 1 | 1 | 0 | 0 | 1 | 1 | 0 | 0 | 0 | 0 | 1 | 2 | 3 | 2 | 2 | 2 | 2 | 3 | 2 | 1 | 1 | 1 | 1 | 1 | 0 | 0 | 0 | | | | | | | | | | | | | | | | | | | |
| 29 | NR_137027.1_Pseudofusicoccum_olivaceum_CBS_124939 | 1 | 1 | 1 | 0 | 0 | 1 | 1 | 0 | 0 | 0 | 0 | 1 | 2 | 3 | 2 | 2 | 2 | 2 | 3 | 1 | 2 | 2 | 2 | 2 | 2 | 0 | 0 | 0 | 0 | | | | | | | | | | | | | | | | | | |
| 30 | NR_155641.1_Pseudofusicoccum_artocarpi_CPC_22796 | 1 | 1 | 1 | 0 | 0 | 1 | 1 | 0 | 0 | 0 | 0 | 1 | 2 | 3 | 2 | 2 | 2 | 2 | 3 | 1 | 2 | 2 | 2 | 2 | 2 | 0 | 0 | 0 | 0 | 0 | | | | | | | | | | | | | | | | | |
| 31 | KP872348.1_Pseudofusicoccum_stromaticum_CBS_138362 | 1 | 1 | 1 | 0 | 0 | 1 | 1 | 0 | 0 | 0 | 0 | 1 | 2 | 3 | 2 | 2 | 2 | 2 | 3 | 1 | 2 | 2 | 2 | 2 | 2 | 0 | 0 | 0 | 0 | 0 | 0 | | | | | | | | | | | | | | | | |
| 32 | NR_145165.1_Kalmusia_variispora_CBS_121517 | 2 | 2 | 2 | 0 | 1 | 1 | 2 | 1 | 1 | 1 | 1 | 2 | 1 | 2 | 1 | 1 | 1 | 1 | 2 | 3 | 3 | 3 | 3 | 3 | 3 | 1 | 1 | 1 | 1 | 1 | 1 | 0 | | | | | | | | | | | | | | | |
| 33 | KF177681.1_Kalmusia_sp._EGJMP31 | 2 | 2 | 2 | 0 | 1 | 1 | 2 | 1 | 1 | 1 | 1 | 2 | 1 | 2 | 1 | 1 | 1 | 1 | 2 | 3 | 3 | 3 | 3 | 3 | 3 | 1 | 1 | 1 | 1 | 1 | 1 | 0 | 0 | | | | | | | | | | | | | | |
| 34 | NR_169984.1_Kalmusia_erioi_MFLU_18-0832 | 2 | 2 | 2 | 0 | 1 | 1 | 2 | 1 | 1 | 1 | 1 | 2 | 1 | 2 | 1 | 1 | 1 | 1 | 2 | 3 | 3 | 3 | 3 | 3 | 3 | 1 | 1 | 1 | 1 | 1 | 1 | 0 | 0 | 0 | | | | | | | | | | | | | |
| 35 | KP325440.1_Kalmusia_italica_MFLUCC_13-0066 | 2 | 2 | 2 | 0 | 1 | 1 | 2 | 1 | 1 | 1 | 1 | 2 | 1 | 2 | 1 | 1 | 1 | 1 | 2 | 3 | 3 | 3 | 3 | 3 | 3 | 1 | 1 | 1 | 1 | 1 | 1 | 0 | 0 | 0 | 0 | | | | | | | | | | | | |
| 36 | NR_153979.1_Kalmusia_longispora_CBS_824.84 | 2 | 2 | 2 | 0 | 1 | 1 | 2 | 1 | 1 | 1 | 1 | 2 | 1 | 2 | 1 | 1 | 1 | 1 | 2 | 3 | 3 | 3 | 3 | 3 | 3 | 1 | 1 | 1 | 1 | 1 | 1 | 0 | 0 | 0 | 0 | 0 | | | | | | | | | | | |
| 37 | KF796674.1_Kalmusia_ebuli_strain_CBS_123120 | 2 | 2 | 2 | 0 | 1 | 1 | 2 | 1 | 1 | 1 | 1 | 2 | 1 | 2 | 1 | 1 | 1 | 1 | 2 | 3 | 3 | 3 | 3 | 3 | 3 | 1 | 1 | 1 | 1 | 1 | 1 | 0 | 0 | 0 | 0 | 0 | 0 | | | | | | | | | | |
| 38 | NR_170054.1_Kalmusia_araucariae_CPC_37475 | 2 | 2 | 2 | 0 | 1 | 1 | 2 | 1 | 1 | 1 | 1 | 2 | 1 | 2 | 1 | 1 | 1 | 1 | 2 | 3 | 3 | 3 | 3 | 3 | 3 | 1 | 1 | 1 | 1 | 1 | 1 | 0 | 0 | 0 | 0 | 0 | 0 | 0 | | | | | | | | | |
| 39 | MN973501.1_Epicoccum_variabile_CBS:119733 | 2 | 2 | 2 | 0 | 1 | 1 | 2 | 1 | 1 | 1 | 1 | 2 | 1 | 2 | 1 | 1 | 1 | 1 | 2 | 1 | 1 | 1 | 1 | 1 | 1 | 1 | 1 | 1 | 1 | 1 | 1 | 1 | 1 | 1 | 1 | 1 | 1 | 1 | 0 | | | | | | | | |
| 40 | MH862956.1_Epicoccum_proteae_CBS_114179 | 2 | 2 | 2 | 0 | 1 | 1 | 2 | 1 | 1 | 1 | 1 | 2 | 1 | 2 | 1 | 1 | 1 | 1 | 2 | 1 | 1 | 1 | 1 | 1 | 1 | 1 | 1 | 1 | 1 | 1 | 1 | 1 | 1 | 1 | 1 | 1 | 1 | 1 | 0 | 0 | | | | | | | |
| 41 | MH861377.1_Epicoccum_plurivorum_CBS_558.81 | 2 | 2 | 2 | 0 | 1 | 1 | 2 | 1 | 1 | 1 | 1 | 2 | 1 | 2 | 1 | 1 | 1 | 1 | 2 | 1 | 1 | 1 | 1 | 1 | 1 | 1 | 1 | 1 | 1 | 1 | 1 | 0 | 0 | 0 | 0 | 0 | 0 | 0 | 0 | 0 | 0 | | | | | | |
| 42 | MH857973.1_Epicoccum_pimprinum_CBS_246.60 | 2 | 2 | 2 | 0 | 1 | 1 | 2 | 1 | 1 | 1 | 1 | 2 | 1 | 2 | 1 | 1 | 1 | 1 | 2 | 1 | 1 | 1 | 1 | 1 | 1 | 1 | 1 | 1 | 1 | 1 | 1 | 1 | 1 | 1 | 1 | 1 | 1 | 1 | 0 | 0 | 0 | 0 | | | | | |
| 43 | NR_158229.1_Epicoccum_catenisporum_CBS_181.80 | 2 | 2 | 2 | 0 | 1 | 1 | 2 | 1 | 1 | 1 | 1 | 2 | 1 | 2 | 1 | 1 | 1 | 1 | 2 | 1 | 1 | 1 | 1 | 1 | 1 | 1 | 1 | 1 | 1 | 1 | 1 | 1 | 1 | 1 | 1 | 1 | 1 | 1 | 0 | 0 | 0 | 0 | 0 | | | | |
| 44 | KF177690.1_Epicoccum_sp._EGJMP14 | 2 | 2 | 2 | 0 | 1 | 1 | 2 | 1 | 1 | 1 | 1 | 2 | 1 | 2 | 1 | 1 | 1 | 1 | 2 | 1 | 1 | 1 | 1 | 1 | 1 | 1 | 1 | 1 | 1 | 1 | 1 | 1 | 1 | 1 | 1 | 1 | 1 | 1 | 0 | 0 | 0 | 0 | 0 | 0 | | | |
| 45 | NR_158267.1_Epicoccum_viticis_CGMCC_3.18344 | 2 | 2 | 2 | 0 | 1 | 1 | 2 | 1 | 1 | 1 | 1 | 2 | 1 | 2 | 1 | 1 | 1 | 1 | 2 | 1 | 1 | 1 | 1 | 1 | 1 | 1 | 1 | 1 | 1 | 1 | 1 | 1 | 1 | 1 | 1 | 1 | 1 | 1 | 0 | 0 | 0 | 0 | 0 | 0 | 0 | | |
| 46 | NR_103631.1_Mucor_strictus_CBS_576.66 | 6 | 6 | 6 | 5 | 5 | 5 | 6 | 5 | 5 | 5 | 5 | 6 | 4 | 5 | 4 | 4 | 4 | 4 | 5 | 4 | 6 | 6 | 6 | 6 | 5 | 5 | 5 | 5 | 5 | 5 | 4 | 4 | 4 | 4 | 4 | 4 | 4 | 4 | 4 | 4 | 4 | 4 | 4 | 4 | 4 | 0 | |
| 47 | NR_103636.1_Mucor_guilliermondii_CBS_174.27 | 3 | 3 | 3 | 3 | 3 | 3 | 3 | 3 | 3 | 3 | 3 | 3 | 2 | 2 | 2 | 2 | 2 | 2 | 2 | 2 | 2 | 2 | 2 | 2 | 3 | 3 | 3 | 3 | 3 | 3 | 2 | 2 | 2 | 2 | 2 | 2 | 2 | 2 | 2 | 2 | 2 | 2 | 2 | 2 | 2 | 3 | 0 |

**Supplementary Table S4.** Summary of metabolites unclassified by NP classifier, found in the GCMS spectra of the fungal extracts.

<table>
<tr><th>Unclassified</th><th>C. gloeosporioides EGJMP3</th><th>C. karstii EGJMP15</th><th>P. hymenocallidicola EGJMP42</th></tr>
<tr>
<td>
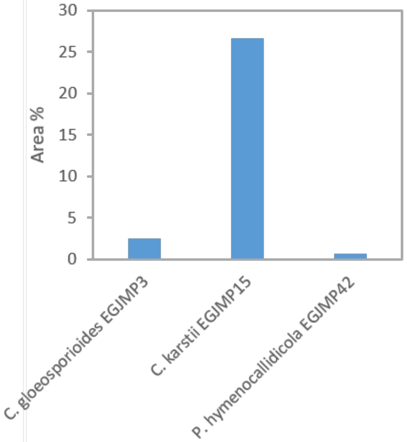

</td>
<td>
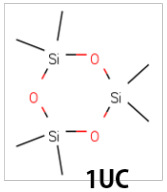

1UC<br>
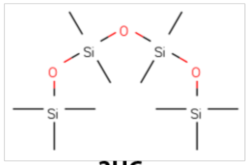

2UC
</td>
<td>
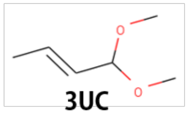

3UC<br>
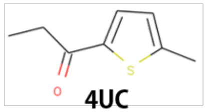

4UC<br>
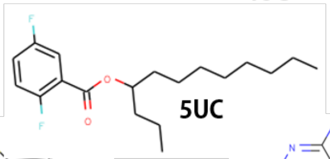

5UC<br>
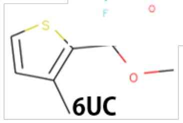

6UC<br>
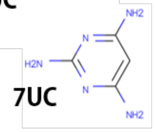

7UC<br>
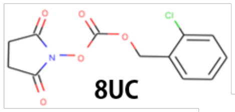

8UC<br>
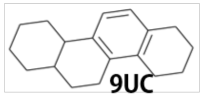
9UC<br>
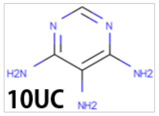

10UC<br>
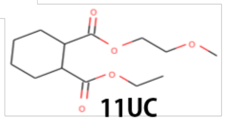

11UC<br>
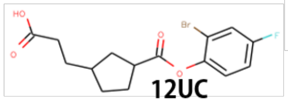

12UC<br>
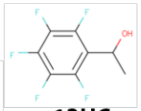

13UC
</td>
<td>
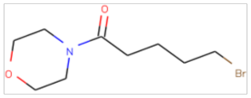

14UC
</td>
</tr>
</table>

**1UC**: Tetrasiloxane, decamethyl-; **2UC**: Cyclotrisiloxane, hexamethyl-; **3UC**: 2-Butene, 1,1-dimethoxy-; **4UC**: 1-Propanone, 1-(5-methyl-2-thienyl)-; **5UC**: 2,5-Difluorobenzoic acid, 5-dodecyl ester; **6UC**: 2-Thiophenecarboxylic acid, 3-methyl-, methyl ester; **7UC**: 2,4,6-Pyrimidinetriamine; **8UC**: N-(2-Chlorobenzyloxy carbonyloxy) succinimide; **9UC**: Chrysene, 1,2,3,4,4a,7,8,9,10,11,12,12a-dodecahydro; **10UC**: 4,5,6-Pyrimidinetriamine; **11UC**: 1,2-Cyclohexanedicarboxylic acid, ethyl 2-methoxyethyl ester; **12UC**: 3-Cyclopentylpropionic acid, 2-bromo-4-fluorophenyl ester; **13UC**: 5-Bromopentanoic acid, morpholide
